# Integrated Transcriptomics Reveals the Functional Architecture of *Plasmodium falciparum* Transcriptional Networks in Severe Malarial Anemia

**DOI:** 10.64898/2026.12.28.777147

**Authors:** Clinton O. Onyango, Shamim W. Osata, Sharley A. Wasena, Ivy Hurwitz, Philip D. Seidenberg, Collins Ouma, Samuel B. Anyona, Kristan A. Schneider, Benjamin H. McMahon, Qiuying Cheng, Douglas J. Perkins

**Affiliations:** Center for Global Health, Department of Internal Medicine, University of New Mexico, Albuquerque, NM 87131, USA; Department of Biomedical Sciences and Technology, School of Public Health and Community Development, Maseno University, Maseno 40100, Kenya; Department of Emergency Medicine, School of Medicine, University of New Mexico, Albuquerque, NM 87131, USA; University of New Mexico-Kenya Global Health Programs, University of New Mexico, Kisumu and Siaya 40100, Kenya; Department of Medical Biochemistry, School of Medicine, Maseno University, Maseno 40100, Kenya; Department of Internal Medicine, Division of Translational Informatics, University of New Mexico, Albuquerque, NM 87131, USA; Theoretical Biology and Biophysics Group, Los Alamos National Laboratory, Theoretical Division, Los Alamos, NM 87545, USA

**Keywords:** *Plasmodium falciparum*, severe malarial anemia, functional genomics, transcriptomics, gene co-expression networks, developmental-stage composition

## Abstract

Malaria remains a leading cause of childhood morbidity and mortality in sub-Saharan Africa, with severe malarial anemia [SMA; hemoglobin (Hb)<6.0 g/dL] representing a life-threatening complication of *Plasmodium falciparum* infection. Although host transcriptional responses to SMA have been partially characterized, the functional organization of parasite transcriptional networks remains poorly understood. Here, we performed parasite transcriptomic profiling in the same cohort of Kenyan children under five years of age in whom we previously characterized host transcriptional responses, including children presenting with SMA (n=20) or non-SMA (n=40; Hb ≥6.0 g/dL). Gene-set enrichment analysis revealed distinct transcriptional programs involving cell-cycle regulation, DNA replication, and RNA processing. Transcriptomic deconvolution identified greater trophozoite and female gametocyte representation and reduced ring-stage signatures in SMA. Developmental-stage adjustment increased the number of differentially expressed genes from 162 to 253, including 176 identified only after adjustment. Weighted gene co-expression network analysis identified a significant SMA-associated module comprising 495 genes enriched for microtubule-based processes, cytoskeletal organization, and motor protein activity. Machine learning using XGBoost and SHAP demonstrated that approximately 21 parasite genes captured most of the transcriptomic information distinguishing SMA from non-SMA, with substantial convergence across differential expression and network analyses. Comparison with an independent Gambian cohort revealed divergent transcriptional programs across severe-malaria phenotypes, along with shared enrichment of microtubule-based movement. Collectively, these findings establish the importance of developmental-stage composition in resolving disease-associated transcriptional signatures and identify microtubule-associated machinery and cytoskeletal organization as prominent molecular features of pediatric SMA. These results provide a framework for investigating the mechanisms underlying severe malaria pathogenesis.

**GRAPHICAL ABSTRACT:** 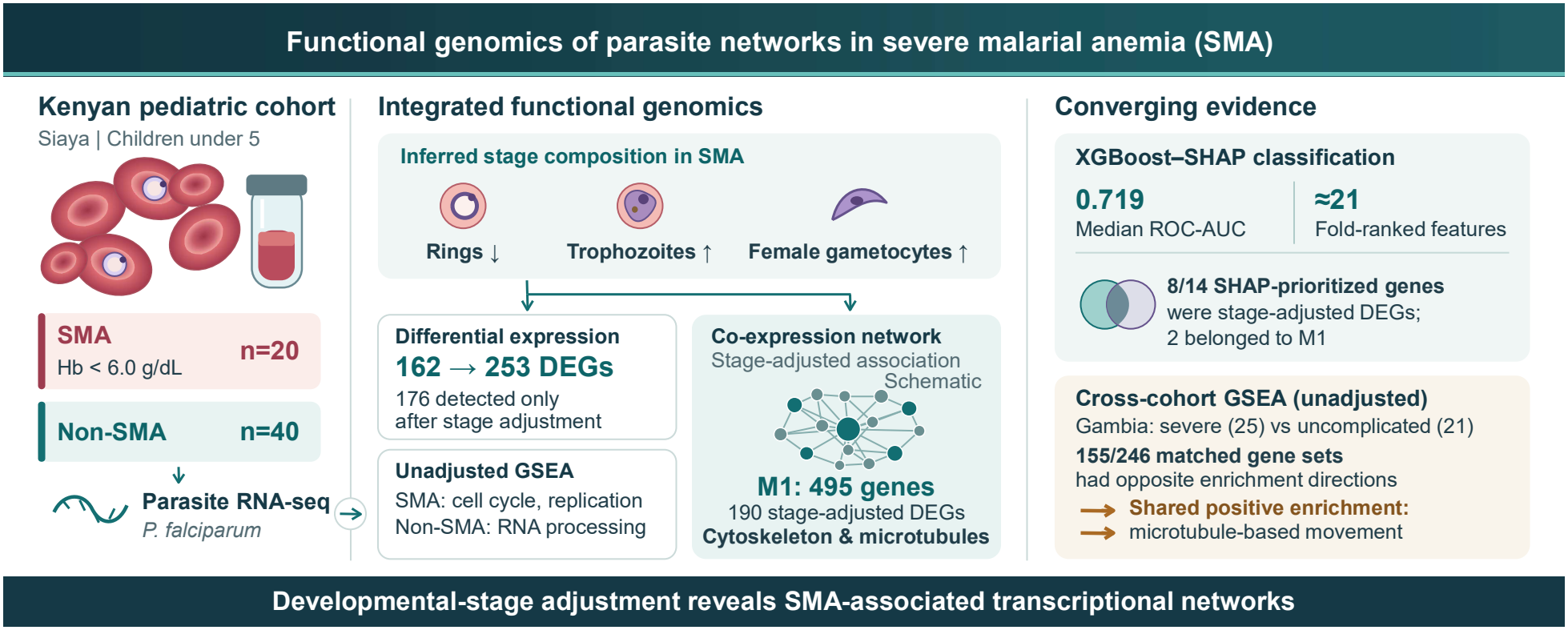

**ARTICLE SUMMARY:** Severe malarial anemia is a life-threatening complication of childhood malaria, yet the underlying parasite biology remains poorly understood. We analyzed parasite gene expression in Kenyan children with and without severe malarial anemia to identify disease-associated molecular signatures. Accounting for parasite developmental stages uncovered previously unrecognized patterns of gene activity involving cellular organization, movement, and red blood cell invasion. Integrating gene expression, biological networks, and machine learning identified key genes for further investigation. Our findings reveal how developmental heterogeneity can mask disease-associated molecular signatures, providing a broadly applicable framework for investigating pathogen biology and advancing understanding of malaria pathogenesis.

## INTRODUCTION

Malaria remains a major global health threat, with an estimated 287 million cases and 634,000 deaths in 2025. The WHO African region accounted for 94% of cases and 95% of deaths, with children under five years of age accounting for approximately 75% of regional malaria-related deaths (WHO 2026). In holoendemic regions such as Siaya County, western Kenya, severe malarial anemia [SMA; hemoglobin (Hb)<6.0 g/dL] (Anyona *et al*. 2024) is among the most common and life-threatening manifestations of severe malaria in children under five (Okoyo *et al*. 2021). The pathogenesis of SMA is multifactorial, involving hemolysis of infected and uninfected erythrocytes, splenic sequestration, dyserythropoiesis, and bone marrow suppression, often complicated by co-infections (Perkins *et al*. 2011).

Although host mechanisms contributing to SMA are increasingly understood, considerably less is known about the functional organization of parasite transcriptional responses associated with SMA. The intraerythrocytic developmental cycle of *Plasmodium falciparum* is characterized by extensive, tightly regulated, stage-specific transcriptional activity (Cowman *et al*. 2012; Painter *et al*. 2018). Whole-blood RNA sequencing (RNA-seq) enables simultaneous characterization of parasite and host transcriptomes (Erath *et al*. 2019), providing opportunities to investigate *in vivo* gene expression during malaria infection (Bradwell *et al*. 2020; Guillochon *et al*. 2022; Lee *et al*. 2018; Tonkin-Hill *et al*. 2018). In Gambian children, 236 parasite genes were differentially expressed between severe malaria (SM) and uncomplicated malaria (UM), with functional enrichment involving RNA processing, hemoglobin catabolism, and protein transport (Lee *et al*. 2018). Similarly, successive infections in Malian children were associated with altered parasite expression of phospholipase A2, Alba 2, and glyceraldehyde-3-phosphate dehydrogenase (GAPDH), with transcriptional profiles tending to distinguish early from later infections (Bradwell *et al*. 2020). Investigations of SM phenotypes other than SMA identified transcriptional alterations involving glycolysis, histone methylation, protein folding, and the tricarboxylic acid cycle (Guillochon *et al*. 2022; Tonkin-Hill *et al*. 2018). More recently, parasite transcriptomic profiling in Malian children identified a single differentially expressed gene encoding a putative HECT-like E3 ubiquitin ligase (PF3D7_0826100) in SMA relative to UM controls without a history of cerebral malaria, compared with 11 differentially expressed genes when controls with a history of cerebral malaria were used (Cummings *et al*. 2025). Collectively, these studies highlight the diversity of parasite transcriptional signatures across infection histories and clinical manifestations of malaria.

A central challenge in interpreting bulk parasite transcriptomes is distinguishing disease-associated transcriptional differences from variation attributable to developmental-stage composition (Bradwell *et al*. 2020; Lee *et al*. 2018; Painter *et al*. 2018). Furthermore, differential expression and functional enrichment analyses alone do not fully resolve how genes are organized into coordinated biological networks (Zhang and Horvath 2005). Integrating developmental-stage adjustment with network-based approaches provides a framework for identifying disease-associated transcriptional programs, functionally related genes, and central network components. In SMA, the organization of these networks and the extent to which parasite transcriptional signatures are shared across other severe malaria phenotypes remain poorly understood.

As such, the *P. falciparum* transcriptome was characterized in a cohort of Kenyan children we previously investigated for host transcriptional responses to SMA (Anyona *et al*. 2024). The approach included integrating gene-set enrichment, transcriptomic deconvolution, differential expression, and gene co-expression analyses to uncover the functional organization of parasite transcriptional networks associated with SMA while accounting for developmental-stage composition. Interpretable machine learning was used to prioritize parasite genes contributing to SMA classification. Comparison with an independent Gambian cohort comprised of children with uncomplicated malaria or severe malaria, characterized by cerebral malaria and/or hyperlactatemia (Lee *et al*. 2018), further examined shared and divergent transcriptional features across severe malaria phenotypes. Together, these analyses establish a functional genomics framework for investigating the molecular architecture of parasite transcriptional networks in pediatric SMA.

## METHODS

### Study Area and Participants

The study was conducted between March 2017 and September 2020 at Siaya County Referral Hospital (SCRH) in western Kenya, a *P. falciparum* holoendemic transmission region with high rates of malaria-related morbidity and mortality among children under five years of age (Okoyo *et al*. 2021; Ong’echa *et al*. 2006). Children were eligible for enrollment if they were 1-59 months of age, had *P. falciparum* parasitemia of any density, presented with an axillary temperature ≥37.5 °C, resided within 25 km of SCRH, had written informed consent provided by a parent or legal guardian, and were willing to return for a day-14 follow-up visit. Children were excluded if they experienced a malaria episode within the preceding month, or presented with clinical signs consistent with cerebral malaria, an exceedingly rare feature of severe malaria in this region.

A total of 577 children were enrolled. At enrollment, demographic and clinical information were collected, a physical examination was performed, and peripheral blood was obtained before initiation of antimalarial treatment. Children were classified as having severe malarial anemia (SMA; Hb < 6.0 g/dL; n=124) or non-SMA malaria (Hb ≥ 6.0 g/dL; n=453). The population-specific Hb threshold was previously established through mortality-based modeling of 19,231 longitudinal hemoglobin measurements obtained from 1,644 children followed over 36 months in western Kenya (Anyona *et al*. 2024).

For transcriptomic analyses, children with SMA and non-SMA malaria were selected to attain comparable age and sex distributions between groups. Participants with laboratory-confirmed HIV-1 infection and/or bacteremia were excluded. Whole-blood RNA-seq was performed on samples collected at enrollment, before treatment, from 66 children (SMA, n=25; non-SMA, n=41). Pre- and post-HIV test counseling was provided to parents or legal guardians of all participants. All children received treatment according to Ministry of Health Kenya guidelines.

### Ethics Statement

The study was approved by the University of New Mexico Health Sciences Center Human Research Review Committee (protocol no. 17-445) and the Maseno University Scientific and Ethics Review Committee (protocol no. MSU/DRPI/MUERC/00510/18). Written informed consent was provided by the parents or legal guardians of the study participants.

### Sample Collection and Laboratory Procedures

Peripheral blood (3-4 mL) was collected by venipuncture from each study participant on enrollment (day 0) prior to initiation of antimalarial therapy. Thick and thin Giemsa-stained blood smears were prepared and examined microscopically under a 100x oil-immersion objective to determine *Plasmodium* infection and density (Ong’echa *et al*. 2006).

Hemoglobin concentrations and complete blood counts (CBCs) were determined using the DxH 500 hematology analyzer (Beckman Coulter, Inc., Miami, FL, USA). HIV-1 infection, bacteremia, and hemoglobin variants were evaluated for all children to identify potential contributors to severe anemia and to determine eligibility for the transcriptomic analyses. HIV-1 exposure was assessed serologically using the Uni-Gold™ HIV test (Trinity Biotech USA Inc., Jamestown, NY, USA) and Determine™ HIV-1/2 test (Abbott Diagnostics Scarborough, Inc., Scarborough, ME, USA). Samples reactive by either rapid test were subsequently evaluated for HIV-1 infection by nested proviral DNA PCR, as previously described (Otieno *et al*. 2006).

To assess bacteremia, ∼1.0 mL of venipuncture blood was inoculated into the automated BACTEC 9050 system (Becton, Dickinson and Company, Franklin Lakes, NJ, USA). Positive cultures were evaluated by Gram staining and subcultured on blood agar, chocolate agar, or MacConkey agar (Were *et al*. 2011). Bacterial isolates were identified using API biochemical galleries (bioMérieux Inc., Durham, NC, USA) (Were *et al*. 2011). Major hemoglobin variants (i.e., HbA, HbS, HbC, and HbF) were characterized by cellulose acetate electrophoresis (Helena Bio-Sciences, Beaumont, TX, USA).

For transcriptomic analyses, an aliquot of peripheral blood (∼500 µL) was mixed with an equal volume of Trizol^®^ reagent (Thermo Fisher Scientific Inc., Waltham, MA, USA) and stored at -80 °C until RNA isolation.

### RNA Isolation

Total RNA was isolated from peripheral blood preserved in TRIzol^®^ reagent using the E.Z.N.A.^®^ Total RNA Kit I (Omega Bio-Tek Inc., Norcross, GA, USA). To remove contaminating genomic DNA, RNA samples were treated with RNase-free DNase I (New England Biolabs, Ipswich, MA, USA). RNA concentration was measured using a NanoDrop 2000 Spectrophotometer (Thermo Fisher Scientific), and RNA integrity was assessed using an Agilent 2100 Bioanalyzer (Agilent Technologies, Santa Clara, CA, USA).

### Library Construction for RNA Sequencing

A total of 1 μg of RNA with an RNA integrity number (RIN) >8, following globin mRNA depletion, was used for sequencing library preparation. Libraries were constructed using NEBNext^®^ Ultra^TM^ RNA Library Prep Kit for Illumina^®^ (New England BioLabs Inc.). Briefly, mRNA was enriched using poly-T oligo-attached magnetic beads and fragmented using divalent cations at elevated temperature in 2X NEBNext First Strand Synthesis Reaction Buffer. First-strand cDNA was synthesized using random hexamer primers and M-MuLV Reverse Transcriptase (RNase H), followed by second-strand cDNA synthesis using DNA Polymerase I and RNase H. The resulting cDNA fragments were ligated to NEBNext adaptors and amplified by PCR. Final PCR products were purified, and library quality was assessed using an Agilent 2100 Bioanalyzer (Agilent Technologies).

### RNA Sequencing and Data Pre-processing

Clustering generation of index-coded samples was performed using the cBot Cluster Generation System with the PE Cluster Kit cBot-HS (Illumina Inc.). Paired-end sequencing was conducted on an Illumina^®^ NovaSeq S4 platform (Illumina Inc.), generating >20 million high-quality, mappable reads per sample.

Quality control and pre-processing of raw FASTQ reads were performed using fastp (Chen *et al*. 2018). Adapter-contaminated reads, reads containing poly-N sequences, and low-quality reads and bases were removed to generate clean reads for downstream analyses. All subsequent analyses were performed using the resulting filtered reads.

### Mapping to the Plasmodium Reference Genome and Gene Quantification

To complement our previously published host transcriptomic analysis generated from the same RNA sequencing libraries (Anyona *et al*. 2024), clean sequencing reads were analyzed for parasite gene expression by alignment to the *P. falciparum* Kenyan isolate (PFKE01 release 51) reference genome, obtained from PlasmoDB (Otto *et al*. 2018). Clean RNA-seq reads were aligned to the PFKE01 reference genome using Bowtie 2 (Langmead and Salzberg 2012), and gene-level read counts were quantified using HTSeq v0.6.1 (Anders *et al*. 2015). Samples failing quality control criteria and/or containing <10,000 reads mapped to the PFKE01 genome were excluded from downstream analyses. This resulted in the removal of six samples (5 SMA and 1 non-SMA). The final dataset included 60 samples comprising 20 SMA and 40 non-SMA cases. Gene expression counts were normalized to transcripts per million (TPM) to account for transcript length and sequencing depth. Expression profiles were obtained for 3,155 annotated *P. falciparum* protein-coding genes. For downstream analyses requiring 3D7-based annotations, PFKE01 gene identifiers were mapped to their corresponding PF3D7 orthologs using PlasmoDB.

### Demographic, Clinical, and Laboratory Characteristics of the Study Participants

Demographic, clinical, and laboratory characteristics of the study participants at enrollment were analyzed using IBM SPSS Statistics version 23.0 (IBM Corp., Armonk, NY, USA). Comparisons between the SMA and non-SMA groups were performed using Fisher’s exact test for categorical variables and the Mann-Whitney *U* test for continuous variables. Statistical significance was defined as *p*≤0.050. Continuous variables are presented as medians and interquartile ranges (IQRs), and categorical variables as counts and percentages.

### Gene-set enrichment analysis and functional network visualization

Gene-set enrichment analysis (GSEA) was performed using a pre-ranked list of *P. falciparum* genes to identify functional gene sets associated with SMA and non-SMA in GSEA software (version 4.4.0; Broad Institute, Cambridge, MA, USA) (Mootha *et al*. 2003; Subramanian *et al*. 2005). Gene Ontology (GO) annotations for the *P. falciparum* 3D7 reference genome were obtained from PlasmoDB release 71 using the comprehensive and curated GO annotation files in Gene Association File (GAF) format. Extraction of gene-to-GO associations for biological process (BP), molecular function (MF), and cellular component (CC) categories was performed in Python 3.15.3. Annotations containing the qualifier NOT were excluded, and gene identifiers were restricted to those represented in the preranked transcriptomic dataset. Duplicate gene assignments within individual GO terms were removed. Gene sets containing 10-500 genes were retained and formatted as Gene Matrix Transposed (GMT) files. GO annotations were combined with Kyoto Encyclopedia of Genes and Genomes (KEGG) pathway gene sets to construct the functional gene-set database.

Preranked GSEA was performed using GSEA software on 3,020 *P. falciparum* genes mapped to their PF3D7 orthologs and ranked by stage-unadjusted edgeR signed Z-scores comparing SMA with non-SMA. The analysis employed the weighted enrichment statistic, 1,000 permutations, gene-set size limits of 10–500 genes, and mean-division normalization. Gene identifiers were analyzed without collapsing or remapping, and the random seed was set to 149. Enrichment was quantified using normalized enrichment scores (NES), with positive and negative values indicating enrichment toward the SMA and non-SMA ends of the ranked gene list, respectively. Statistical significance was assessed using permutation-based FDR *q*-values calculated by GSEA, with an FDR threshold of 0.05.

Significant gene sets were used to construct a functional enrichment network in Cytoscape (Shannon *et al*. 2003). The 78 significant gene sets, comprising 25 enriched in SMA and 53 enriched in non-SMA, were represented as nodes. Pairwise gene-set similarity was calculated using the Jaccard index, defined as the number of shared genes divided by the total number of unique genes in the two sets. Edges were retained for gene-set pairs with a Jaccard similarity of at least 0.15, yielding 114 connections. Node attributes included gene-set category, enrichment direction, NES, FDR q-value, and gene-set size. For visualization, FDR q-values reported as zero were assigned a minimum value of 0.0005 for color scaling; the original uncapped values were retained for significance testing. Functionally related gene sets were grouped and annotated according to their shared biological functions.

Representative functional categories were visualized using normalized enrichment scores and FDR q-values. GSEA enrichment plots were generated in R (version 4.4.1) to illustrate the distribution of selected gene-set members across the ranked parasite transcriptome.

### Weighted Gene Co-expression Network Analysis (WGCNA)

Weighted gene co-expression network analysis (WGCNA) was performed in R (version 4.4.1) using the WGCNA package (Langfelder and Horvath 2008) to characterize *P. falciparum* transcriptional co-expression patterns in children with SMA and non-SMA. The analysis included TPM-normalized expression data for 3,155 parasite genes identified by mapping RNA-seq reads to the PFKE01 reference genome. Gene expression values were log-transformed, and genes with no expression variability were excluded before network construction. A soft-thresholding power of 12.5 was selected based on the scale-free topology criterion (R²>0.8). Co-expression modules were identified using hierarchical clustering of the topological overlap matrix (TOM), followed by dynamic tree cutting with a minimum module size of 75 genes. Each module was assigned a distinct color for visualization and downstream analysis.

For each module, the module eigengene (ME), defined as the first principal component of the expression profiles of genes within the module, was calculated and correlated with SMA status using Pearson correlation analysis. Nominal *p*-values were adjusted for multiple testing using the Benjamini-Hochberg correction. We calculated module membership (MM), defined as the correlation between individual gene expression and the corresponding module eigengene, and intramodular connectivity (kWithin). Genes with the highest kWithin values were designated as module hub genes.

Functional enrichment analysis of genes within the selected modules was performed using the gprofiler2 R package (Kolberg *et al*. 2023). PFKE01 gene identifiers were mapped to their corresponding PF3D7 orthologs before enrichment analysis. GO and KEGG annotations were evaluated using the hypergeometric test, with multiple-testing correction performed using the g:SCS (Set Counts and Sizes) method implemented in g:Profiler. Enrichment results were visualized using the Scientific and Research Plot (SRplot) platform (Tang *et al*. 2023).

### Transcriptomic Deconvolution of P. falciparum Developmental Stages

Transcriptomic deconvolution was performed using CIBERSORTx (Newman *et al*. 2019) to estimate the relative transcriptional contributions of *P. falciparum* developmental stages within individual parasite RNA-seq samples. Reference data, including the signature matrix and single-cell RNA-seq expression matrix, were obtained from a previously published single-cell transcriptomic study (Tebben *et al*. 2022). Five parasite developmental-stage categories were evaluated: rings, trophozoites, schizonts, female gametocytes, and male gametocytes. S-mode batch correction was applied to account for technical differences between the single-cell reference and bulk RNA-seq datasets, and 500 permutations were specified for CIBERSORTx statistical inference.

Inferred developmental-stage contributions were compared between children with SMA (n=20) and non-SMA (n=40) using the Mann–Whitney U test, and developmental-stage distributions were visualized using GraphPad Prism version 9.0 (GraphPad Software, Inc., Boston, MA, USA). Pairwise relationships among the five inferred developmental-stage contributions across all 60 samples were evaluated using Spearman rank correlation analysis and visualized as a correlation matrix.

### Developmental-Stage Adjustment of P. falciparum Differential Gene Expression

To assess how parasite developmental-stage composition influences SMA-associated transcriptional differences, we performed stage-unadjusted and stage-adjusted analyses using parasite RNA-seq data from children with SMA (n=20) and non-SMA (n=40). For principal component analysis (PCA), transcript abundance was transformed as log_2_(TPM + 1). Stage-adjusted expression values were generated by fitting gene-wise linear models incorporating clinical group and CIBERSORTx-derived developmental-stage contributions, then subtracting the fitted developmental-stage effects while preserving the clinical-group component. Trophozoite, schizont, female gametocyte, and male gametocyte contributions were included, with rings omitted as the reference stage to avoid collinearity. PCA was performed on gene-centered expression matrices using prcomp() function in R.

Differential gene expression was analyzed using edgeR with raw counts for the 3,155 annotated PFKE01 protein-coding genes, followed by expression filtering (filterByExpr) and trimmed mean of M-values (TMM) normalization. Three analytical approaches were compared: the edgeR exact test, a stage-unadjusted generalized linear model (GLM), and a stage-adjusted GLM incorporating developmental-stage covariates. The GLM design formulas were specified as follows:

Stage-unadjusted model:

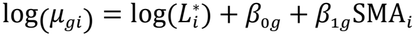

Stage-adjusted model:

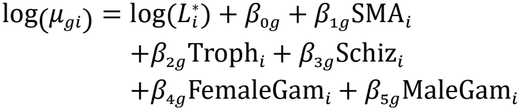

Here, μ^gi^ denotes the expected read count for gene g in sample i, L_i_^*^ represents the effective library size after trimmed mean of M-values (TMM) normalization, β_0_g is the gene-specific intercept, β_1_g represents the SMA-associated effect (SMA=1; non-SMA=0), and β_2_g–β_5_g represent the effects of CIBERSORTx-derived TPM-based trophozoite, schizont, female gametocyte, and male gametocyte contributions, with rings omitted as the reference developmental stage to avoid collinearity. GLMs were fitted using robust dispersion estimation and quasi-likelihood methods, with SMA-associated differential expression evaluated using quasi-likelihood F-tests. Differentially expressed genes (DEGs) were defined by a Benjamini–Hochberg false discovery rate (FDR) < 0.05, and overlap among the three DEG sets was assessed using a Venn diagram.

The effect of developmental-stage adjustment on expression magnitude was evaluated by comparing gene-level log_2_ fold changes between the stage-unadjusted and stage-adjusted GLMs. The paired change in absolute log_2_ fold change was calculated as |log_2_FC_adjusted| - |log_2_FC_unadjusted|, with negative and positive values indicating attenuation and amplification, respectively. Median paired changes, proportions of genes exhibiting attenuation or amplification, and directional concordance were calculated for DEGs shared across all three analyses and those identified exclusively after adjustment.

Functional enrichment analysis was performed using g:Profiler on five DEG sets: those identified by each of the three approaches, the 66 DEGs shared across all three, and the 176 identified exclusively by the stage-adjusted GLM. PFKE01 identifiers were mapped to PF3D7 orthologs, and GO and KEGG annotations were evaluated using hypergeometric overrepresentation testing with g:SCS multiple-testing correction. Enrichment results were visualized as a dot plot in R.

### Stage-Adjusted Co-expression Module Associations and Functional Characterization

To determine whether parasite co-expression modules were associated with SMA independently of developmental-stage composition, module eigengenes from WGCNA were evaluated using linear regression. Stage-unadjusted and stage-adjusted models were specified as follows:

Stage-unadjusted model:

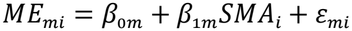

Stage-adjusted model:

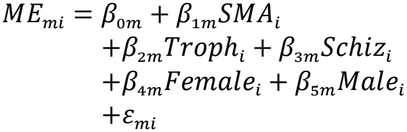

Here, ME_mi_ represents the eigengene of module m in sample i, β_0m_ is the module-specific intercept, and β_1m_ represents the SMA-associated effect (SMA=1; non-SMA=0). Coefficients β_2m_–β_5m_ represent the effects of CIBERSORTx-derived trophozoite, schizont, female gametocyte, and male gametocyte contributions, respectively, with rings omitted as the reference developmental stage to avoid collinearity. The residual term is represented by ε_mi_. For each of the 12 modules, SMA association coefficients (β), 95% confidence intervals, and two-sided *p*-values were estimated, with Benjamini-Hochberg correction applied across modules (FDR<0.05).

M1, the only module significantly associated with SMA after stage adjustment, was further characterized by g:Profiler enrichment analysis of all 495 constituent genes and the 190 stage-adjusted DEGs. Gene Ontology and KEGG enrichment results were compared to distinguish overall module functions from those associated with SMA. Intramodular connectivity (kWithin; summed weighted connections within M1) and module membership (correlation with the module eigengene) were evaluated alongside stage-adjusted log_2_FC, FDR, and gene annotations to identify highly connected, differentially expressed genes for biological interpretation.

### Machine Learning Classification of SMA Using P. falciparum Gene Expression Profiles

To evaluate whether *P. falciparum* gene expression distinguished SMA from non-SMA, XGBoost classification (Python package v1.7.6) was performed using (i) 3,155 parasite genes, (ii) clinical covariates [i.e., age, sex, and sickle cell genotypes (one-hot encoded using HbAA as the reference category, with binary indicators for HbAS and HbSS)], or (iii) genes combined with clinical covariates (Chen and Guestrin 2016). Models used 100 estimators, a maximum depth of 3, and a learning rate of 0.1. Performance was assessed by stratified five-fold cross-validation repeated 200 times with shuffling and summarized as the median area under the receiver operating characteristic curve (ROC-AUC) and interquartile range (IQR) across held-out folds.

Feature importance was evaluated using SHAP (SHapley Additive exPlanations; v0.49.1) (Lundberg and Lee 2017). Interventional TreeSHAP values calculated on held-out samples were summarized using median absolute and signed SHAP values, and distributions were visualized with beeswarm plots. For incremental top-*k* modeling (*k*=1-50), parasite genes were ranked by mean absolute SHAP values within each training fold, and separate XGBoost models were fitted to the top-*k* genes and evaluated on held-out samples. Selection stability was assessed as the frequency with which each gene appeared among the top 20 across 1,000 training folds, with ≥50% selection defining consistently prioritized genes. The 14 genes with non-zero median absolute SHAP importance were compared with stage-adjusted differential expression (FDR<0.05), WGCNA module membership, and functional annotations. DEG enrichment was assessed using a one-sided Fisher’s exact test against the 3,129 genes tested by stage-adjusted differential-expression analysis. Consistently prioritized genes were similarly evaluated for differential expression and membership in the SMA-associated M1 module.

### Independent cross-cohort comparison of parasite transcriptional responses and functional enrichment

To assess whether parasite transcriptomic patterns identified in SMA were also present in an independent severe-malaria cohort, we searched for publicly available *P. falciparum* transcriptomic datasets with comparable clinical phenotypes. Because no independent dataset directly comparing SMA with non-SMA was identified from our search, we selected the dataset reported by Lee *et al*. (Lee *et al*. 2018) (accession no. E-MTAB-6413) as the closest available severe malaria comparison. The dataset included whole-blood transcriptomic profiles from an independent cohort of Gambian children aged 1.5 to 15 years with uncomplicated *P. falciparum* malaria (UM, n=21) or severe malaria (SM, n=25). The SM group included children with cerebral malaria and/or hyperlactatemia but no cases of severe anemia, whereas the UM group included children with *P. falciparum* parasitemia without severe malaria manifestations. Comparisons were therefore interpreted as cross-phenotype assessments rather than direct replication of the Kenyan SMA findings.

#### Cross-cohort gene-level comparison

Parasite genes were matched between the Kenyan and Gambian datasets using corresponding gene identifiers and ortholog annotations. For genes represented in both datasets, log_2_ fold changes were compared between Kenyan SMA and non-SMA and Gambian SM and UM. Pearson and Spearman correlation coefficients were calculated to assess agreement in effect sizes and ranks, respectively. Directional concordance was defined as the proportion of matched genes exhibiting the same sign of log_2_ fold change in both cohorts.

#### Developmental-stage deconvolution and adjustment

Parasite developmental-stage composition in the Gambian cohort was estimated using CIBERSORTx, applying the same five-stage framework used for the Kenyan samples: rings, trophozoites, schizonts, female gametocytes, and male gametocytes. Inferred stage proportions were compared between Gambian SM and UM using two-sided Mann-Whitney U tests. To evaluate the influence of developmental-stage composition on disease-associated transcription, differential-expression analyses were compared before and after adjustment for inferred parasite stage contributions. Changes in log_2_ fold differences, attenuation of effect magnitudes, and the number of genes retaining significance after post-hoc correction were evaluated separately for each cohort. For genes identified as differentially expressed in both cohorts under the stage-unadjusted analyses, effect estimates before and after developmental-stage adjustment were compared to assess their sensitivity to stage composition.

#### Cross-cohort gene-set enrichment analysis

Functional concordance was evaluated using GSEA of stage-unadjusted edgeR signed-Z gene rankings from each cohort. Parasite genes were mapped to corresponding PF3D7 identifiers, and enrichment was assessed using *P. falciparum* GO and KEGG gene sets. Gene sets evaluated in both cohorts were matched by pathway identifier, and normalized NES were compared. Concordant enrichment was defined by NES values having the same sign in both cohorts, whereas opposing signs indicated divergent enrichment directions. Gene sets reaching a FDR q<0.05 in the Gambian cohort were examined individually to compare their enrichment magnitudes and directions with the Kenyan cohort. Positive NES values indicated enrichment toward severe disease within each cohort, and negative values indicated enrichment toward the corresponding (non-severe) comparison group. Because GSEA used stage-unadjusted rankings, these analyses were interpreted separately from the developmental-stage-adjusted differential-expression comparisons.

## RESULTS

### Enrollment Characteristics of the Study Cohort

Age- and sex-matched children presenting with peripheral *P. falciparum* parasitemia (any density) were stratified at enrollment, prior to treatment interventions, into SMA (Hb<6.0 g/dL, n=20) and non-SMA (Hb≥6.0 g/dL, n=40). **Table 1** summarizes the demographic, clinical, and laboratory characteristics of the study participants.

**Table 1.** Demographic, Clinical, and Laboratory Characteristics of Study Participants at Enrollment.

| **Characteristics** | **Non-SMA<br>(Hb≥6.0 g/dL)** | **SMA<br>(Hb<6.0 g/dL)** | ***p*-value** |
|---|---|---|---|
| No. of participants (n=60) | 40 | 20 |  |
| Sex, n (%) |  |  |  |
| Male | 19 (47.5) | 9 (45.0) | 1.000<sup>a</sup> |
| Female | 21 (52.5) | 11 (55.0) |  |
| Age, months | 23.5 (22.3) | 22.5 (27.5) | 0.724<sup>b</sup> |
| Glucose, mmol/L | 5.1 (2.4) | 4.7 (1.9) | 0.709<sup>b</sup> |
| Admission temperature, °C | 38.0 (1.1) | 37.7 (0.9) | **0.030<sup>b</sup>** |
| **Hematological Parameters** |  |  |  |
| Hemoglobin, g/dL | 9.9 (1.4) | 4.6 (1.0) | NA |
| Hematocrit, % | 30.0 (5.4) | 14.7 (2.7) | **3.54e-10<sup>b</sup>** |
| Red blood cells, × 10<sup>6</sup>/µL | 4.3 (0.9) | 1.9 (0.8) | **4.33e-10<sup>b</sup>** |
| Red cell distribution width, % | 18.5 (2.8) | 21.6 (7.9) | **0.003<sup>b</sup>** |
| Mean corpuscular volume, fL | 69.5 (8.4) | 80.1 (28.8) | **0.003<sup>b</sup>** |
| Mean corpuscular haemoglobin, pg | 22.7 (4.2) | 25.9 (9.2) | 0.051<sup>b</sup> |
| Platelets, ×10<sup>3</sup>/µL | 144.0 (99.3) | 100.0 (159.5) | 0.981<sup>b</sup> |
| Platelet distribution width, % | 16.5 (1.2) | 17.2 (1.0) | 0.441<sup>b</sup> |
| Mean platelet volume, fL | 8.3 (2.5) | 8.0 (2.4) | 0.190<sup>b</sup> |
| White blood cells, ×10<sup>3</sup>/µL | 11.0 (6.8) | 21.4 (10.1) | **0.001<sup>b</sup>** |
| Lymphocytes, ×10<sup>3</sup>/µL | 3.7 (1.8) | 7.5 (10.1) | **1.14e-04<sup>b</sup>** |
| Monocytes, ×10<sup>3</sup>/µL | 1.2 (1.3) | 1.7 (1.7) | 0.063<sup>b</sup> |
| Neutrophils, ×10<sup>3</sup>/µL | 5.3 (3.4) | 5.2 (8.1) | 0.780<sup>b</sup> |
| Granulocytes, ×10<sup>3</sup>/µL | 6.7 (3.0) | 8.6 (5.1) | 0.540<sup>b</sup> |
| **Parasitological Indices** |  |  |  |
| Parasite density, parasites/µL | 59,417 (81,968) | 29,036 (80,347) | 0.520<sup>b</sup> |
| Geomean parasitemia, /µL | 28,550 (8,060) | 24,160 (10,653) | 0.743<sup>c</sup> |
| **Genetic Variants** |  |  |  |
| Sickle cell genotypes, n (%) |  |  |  |
| HbAA | 35 (87.5) | 14 (70.0) | 0.079<sup>a</sup> |
| HbAS | 4 (10.0) | 2 (10.0) |  |
| HbSS | 1(2.5) | 4 (20.0) |  |

Data presented are the median (interquartile range; IQR) unless otherwise indicated.  Children presenting with malaria at SCRH were stratified by hemoglobin concentration into non-severe malarial anemia (non-SMA; Hb≥6.0 g/dL, n=40) and severe malarial anemia (SMA; Hb<6.0 g/dL, n=20).  <sup>a</sup>Fisher’s exact test with exact *p*-values for homogeneity and <sup>b</sup>Mann-Whitney U test were used to compare the study groups.  Statistical significance was defined as *p*≤0.05.  Significant *p*-values are indicated in bold.  <sup>c</sup>Independent-samples t-test performed on log<sub>10</sub>-transformed values with equal variance; data are back-transformed and presented as geometric mean (SEM).

Children with SMA had lower axillary temperatures (*p*=0.030), although both groups remained febrile, while glucose levels were comparable (*p*=0.709). Consistent with *a priori* Hb-based classification, children with SMA had lower hematocrit levels (*p*=3.54e-10) and red blood cell (RBC) counts (*p*=4.33e-10), accompanied by higher red cell distribution width (*p*=0.003) and mean corpuscular volume (*p*=0.003). White blood cell (*p*=0.001) and lymphocyte counts (*p*=1.14e-04) were also higher in SMA. No significant between-group differences were observed for mean corpuscular hemoglobin, platelet, monocyte, neutrophil, or granulocyte counts (all *p*>0.05). Neither median peripheral parasite density (*p*=0.520) nor geometric mean parasitemia (*p*=0.743) differed significantly between children with SMA and non-SMA. Sickle cell genotype distributions did not differ significantly between groups (*p*=0.079), although HbSS was more frequent among children with SMA.

### Differential Enrichment of P. falciparum Functional Gene Sets in SMA and Non-SMA

GSEA of *P. falciparum* transcriptomic profiles from children with SMA (n=20) and non-SMA (n=40) identified 318 enriched functional gene sets, of which 136 were positively enriched in SMA, and 182 were negatively enriched, corresponding to enrichment in non-SMA (**File S1**). Of these, 78 functional gene sets met the significance threshold (FDR<0.05): 25 were positively enriched in SMA, and 53 were enriched in non-SMA. Functional network enrichment analysis for SMA revealed interconnected clusters associated with microtubule organization and cell division, DNA replication and repair, proteasome-mediated protein degradation, and chromatin and sequence-specific DNA binding (**Figure 1a**). Interconnected clusters associated with non-SMA included ribosome biogenesis and rRNA processing, ribosome and translation, translation initiation, RNA processing and splicing, nucleic acid and RNA binding, RNA polymerase and transcription, and ribosomal large subunit biogenesis (**Figure 1a**).

**Figure 1.**
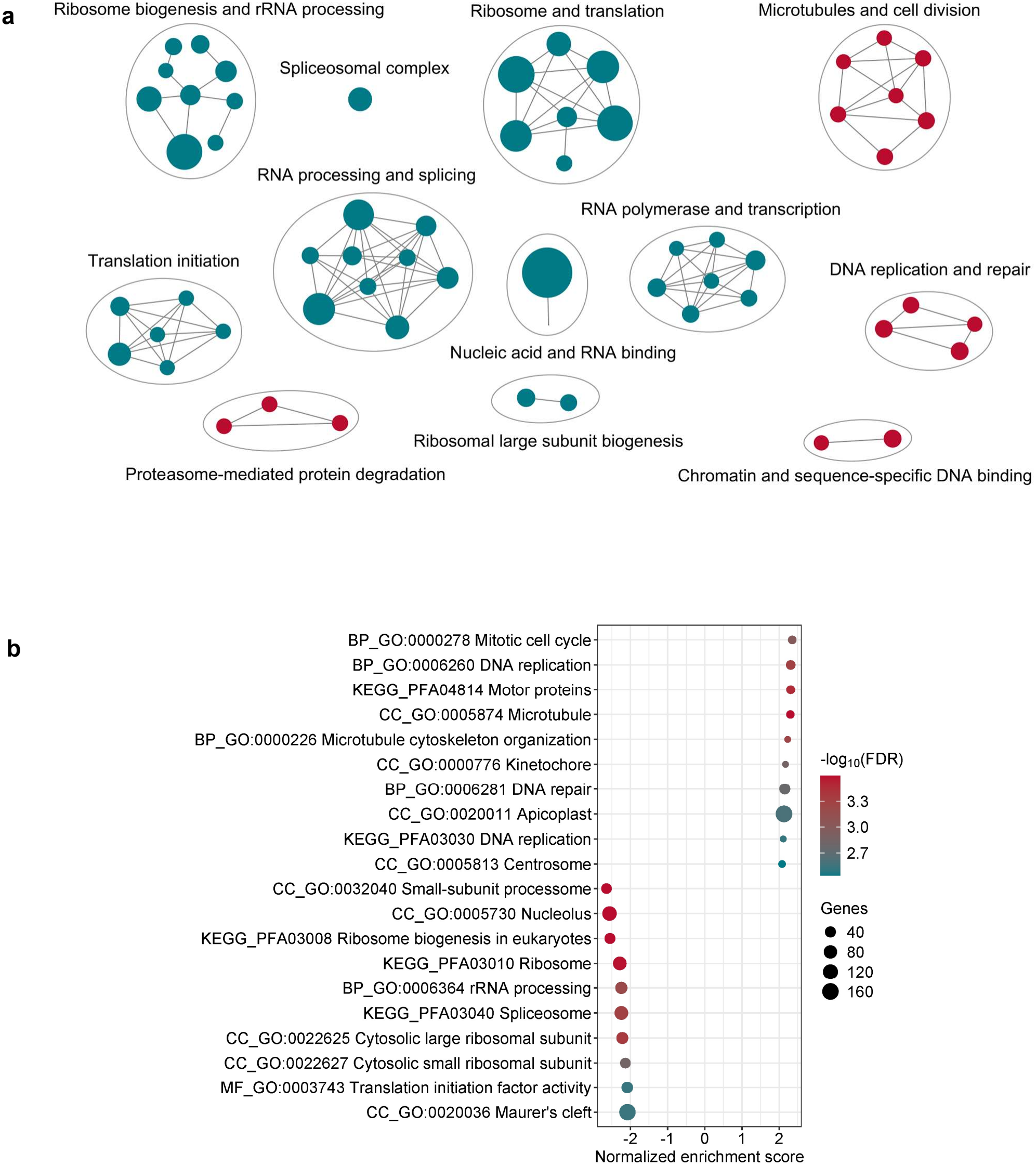
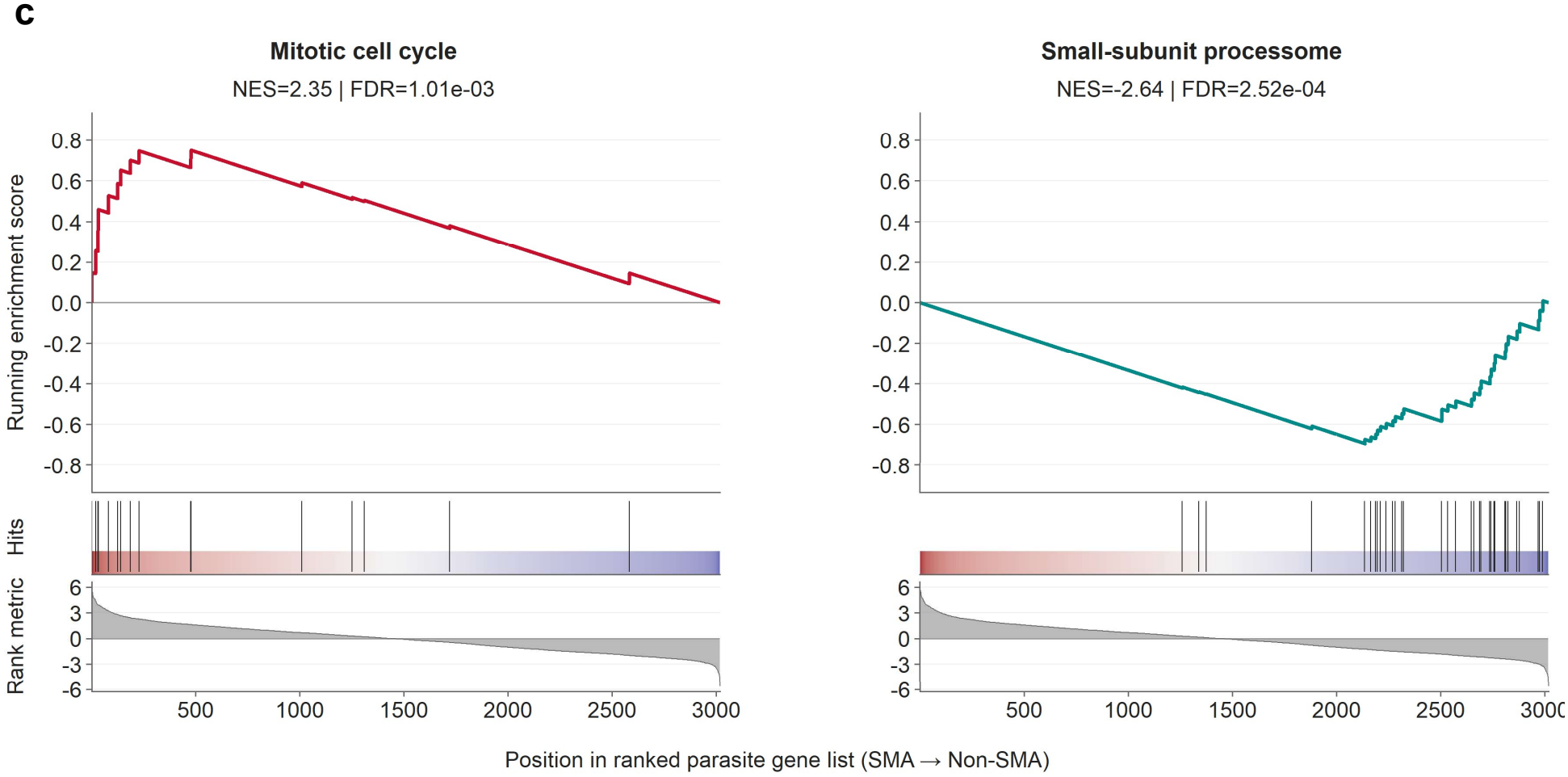
Gene-set enrichment analysis identifies distinct *Plasmodium falciparum* functional signatures associated with severe malarial anemia. (**a**) Cytoscape enrichment network of 78 significantly enriched gene sets (FDR q<0.05), including 25 positively enriched in severe malarial anemia (SMA; n=20) and 53 enriched in non-severe malarial anemia (non-SMA; n=40). Nodes represent Gene Ontology (GO) terms or Kyoto Encyclopedia of Genes and Genomes (KEGG) pathways, with edges connecting gene sets sharing a Jaccard similarity ≥0.15. Node colors indicate enrichment direction and statistical significance, and node sizes represent gene-set size. Functionally related gene sets are grouped and annotated according to their predominant biological processes. (**b**) Normalized enrichment scores (NES) for the 10 highest-ranked positively enriched and 10 highest-ranked negatively enriched gene sets, selected by absolute NES among gene sets with FDR q<0.05. Positive NES values indicate enrichment in SMA, whereas negative values indicate enrichment in non-SMA. Dot size represents the number of genes associated with each enriched term, and color indicates enrichment significance. (**c**) Representative GSEA enrichment plots for the highest-ranked positively enriched gene set, mitotic cell cycle (NES=2.35, FDR *q*=1.01e-03), and the highest-ranked negatively enriched gene set, small-subunit processome (NES=-2.64, FDR *q*=2.52e-04). Running enrichment scores are plotted against the ranked parasite gene list, with vertical ticks indicating the positions of constituent genes. Genes are ranked using signed Z-scores derived from the unadjusted SMA versus non-SMA differential expression analysis. Positive scores correspond to higher expression in SMA and negative scores to higher expression in non-SMA.

The 10 most strongly enriched gene sets in each direction, ranked by absolute NES, revealed distinct functional patterns between SMA and non-SMA (**Figure 1b; File S1**). In SMA, the highest positive enrichment scores were observed for mitotic cell cycle (NES=2.35), DNA replication (NES=2.31), KEGG motor proteins (NES=2.31), microtubule (NES=2.30), microtubule cytoskeleton organization (NES=2.23), kinetochore (NES=2.17), DNA repair (NES=2.15), apicoplast (NES=2.13), KEGG DNA replication (NES=2.11), and centrosome (NES=2.08). In contrast, the strongest enrichment scores in non-SMA, were observed for the small-subunit processome (NES=-2.64), nucleolus (NES=-2.56), KEGG ribosome biogenesis in eukaryotes (NES=-2.55), KEGG ribosome (NES=-2.29), rRNA processing (NES=-2.24), KEGG spliceosome (NES=-2.24), cytosolic large ribosomal subunit (NES=-2.22), cytosolic small ribosomal subunit (NES=-2.14), translation initiation factor activity (NES=-2.09), and Maurer’s cleft (NES=-2.08). All 20 gene sets were significant at FDR<0.05. Representative GSEA plots for the highest-ranked positively and negatively enriched gene sets demonstrated enrichment of mitotic cell cycle in SMA (NES=2.35, FDR=1.01e-03) and small-subunit processome in non-SMA (NES=-2.64, FDR=2.52e-04), respectively (**Figure 1c**).

### P. falciparum Gene Co-expression Modules in SMA and Non-SMA

WGCNA of 3,155 annotated *P. falciparum* genes identified 11 co-expression modules and 839 unassigned genes (M0) using a soft-thresholding power of 12.5 (**Figure 2a and b**). Module-trait correlation analysis identified five modules (M1, M3, M6, M9, and M10) positively associated with SMA following Benjamini–Hochberg correction (r=0.310–0.319; FDR=0.0352 for all five modules (**Figure 2c; Table S1**). However, neither association remained statistically significant after multiple-testing correction. Hub-gene analysis identified ATP-dependent protease ATPase subunit ClpY (*Pf*ClpY; PFKE01_090011900) and heat shock protein 70 (*Pf*HSP70-3; PFKE01_110038600) as the most highly connected genes within M9 and M10, respectively. Both hub genes exhibited high module membership (0.97), with intramodular connectivity (kWithin) values of 18.70 and 19.00, respectively (**Table S1**).

**Figure 2.**
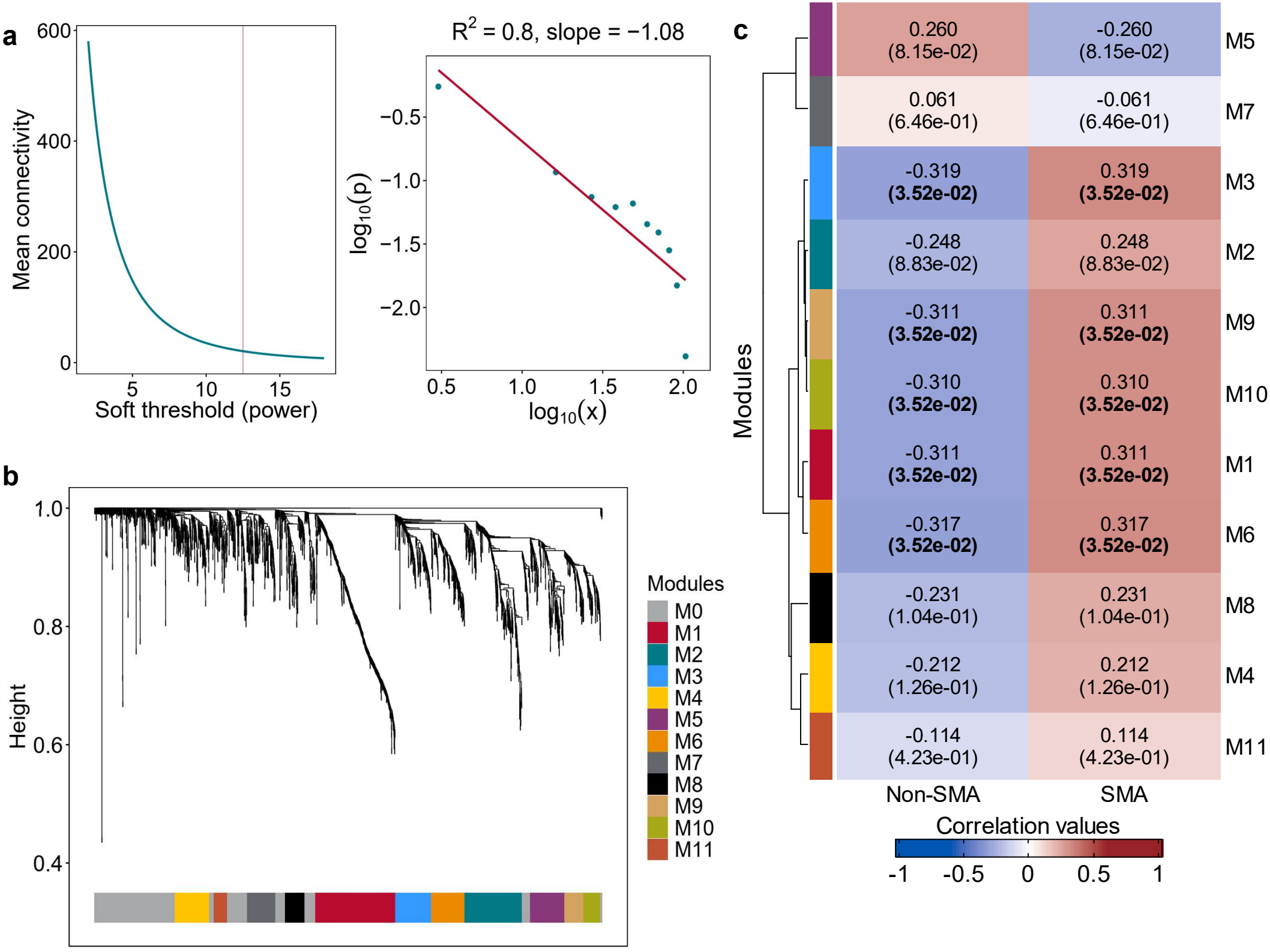
*P. falciparum* gene co-expression modules and their relationships with severe malarial anemia. (**a**) Selection of the soft-thresholding power for weighted gene co-expression network analysis (WGCNA). Scale-free topology fit and mean connectivity across candidate soft-thresholding powers (β), with β=12.5 selected for network construction. The power-law relationship between node connectivity (k) and its frequency distribution p(k) is shown (R^2^=0.80; slope=-1.08). (**b**) Hierarchical clustering dendrogram of *P. falciparum* genes based on topological overlap matrix (TOM) dissimilarity (1-TOM). Each terminal branch represents a gene, and the color bar indicates the 12 co-expression modules identified using dynamic tree cutting. (**c**) Heatmap showing Pearson correlations between module eigengenes and SMA status. Each cell displays the correlation coefficient and Benjamini-Hochberg-adjusted *p*-value (FDR, in parentheses). Red and blue indicate positive and negative correlations, respectively. Five modules (M1, M3, M6, M9, and M10) were significantly associated with SMA (FDR), indicated in bold.

### Altered P. falciparum Developmental Stage Distributions in SMA

Although peripheral parasite densities did not differ significantly between children with SMA and non-SMA (*p*=0.520; see **Table 1**), similar densities do not necessarily reflect a comparable developmental-stage composition of circulating parasites. We therefore applied CIBERSORT-based transcriptomic deconvolution to estimate the relative transcriptional contributions of *P. falciparum* developmental stages in each clinical group (**Figure 3a and b**). Samples from children with SMA exhibited significantly greater inferred contributions from trophozoites (*p*=0.037) and female gametocytes (*p*=0.007), with reduced ring-stage representation (*p*=0.036). Schizont representation was lower in SMA, although the difference was not statistically significant (*p*=0.068), whereas male gametocyte representation was comparable between groups (*p*=0.741; **Figure 3b**). Spearman correlation analysis across all 60 samples revealed strong inverse relationships between trophozoite and schizont (ρ=−0.91) and trophozoite and ring-stage contributions (ρ=−0.83), as well as a strong positive correlation between rings and schizonts (ρ=0.87). Female and male gametocyte contributions were positively correlated (ρ=0.56), whereas relationships between asexual and sexual stages were generally weaker (|ρ|≤0.46; **Figure 3c**).

**Figure 3.**
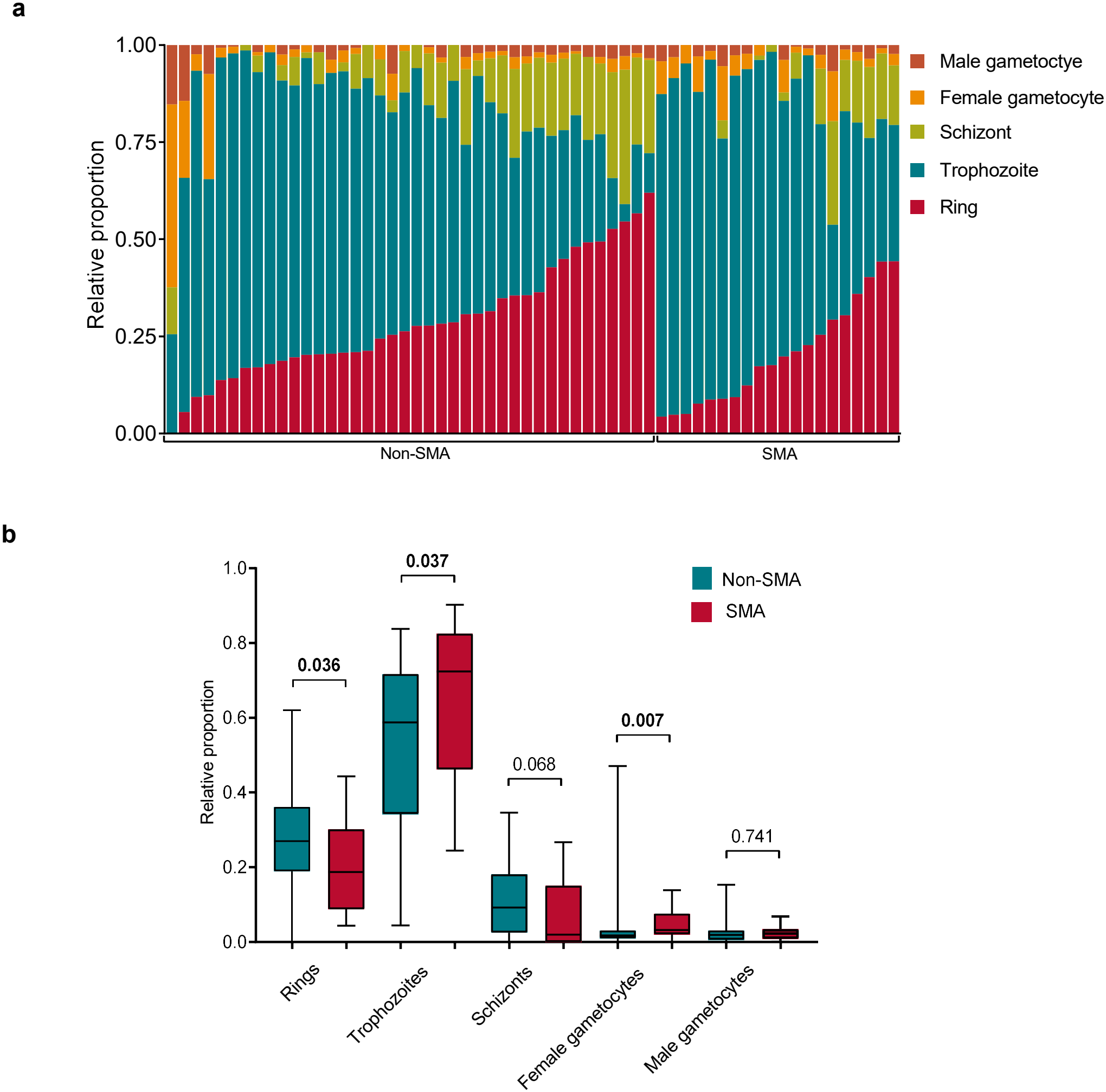
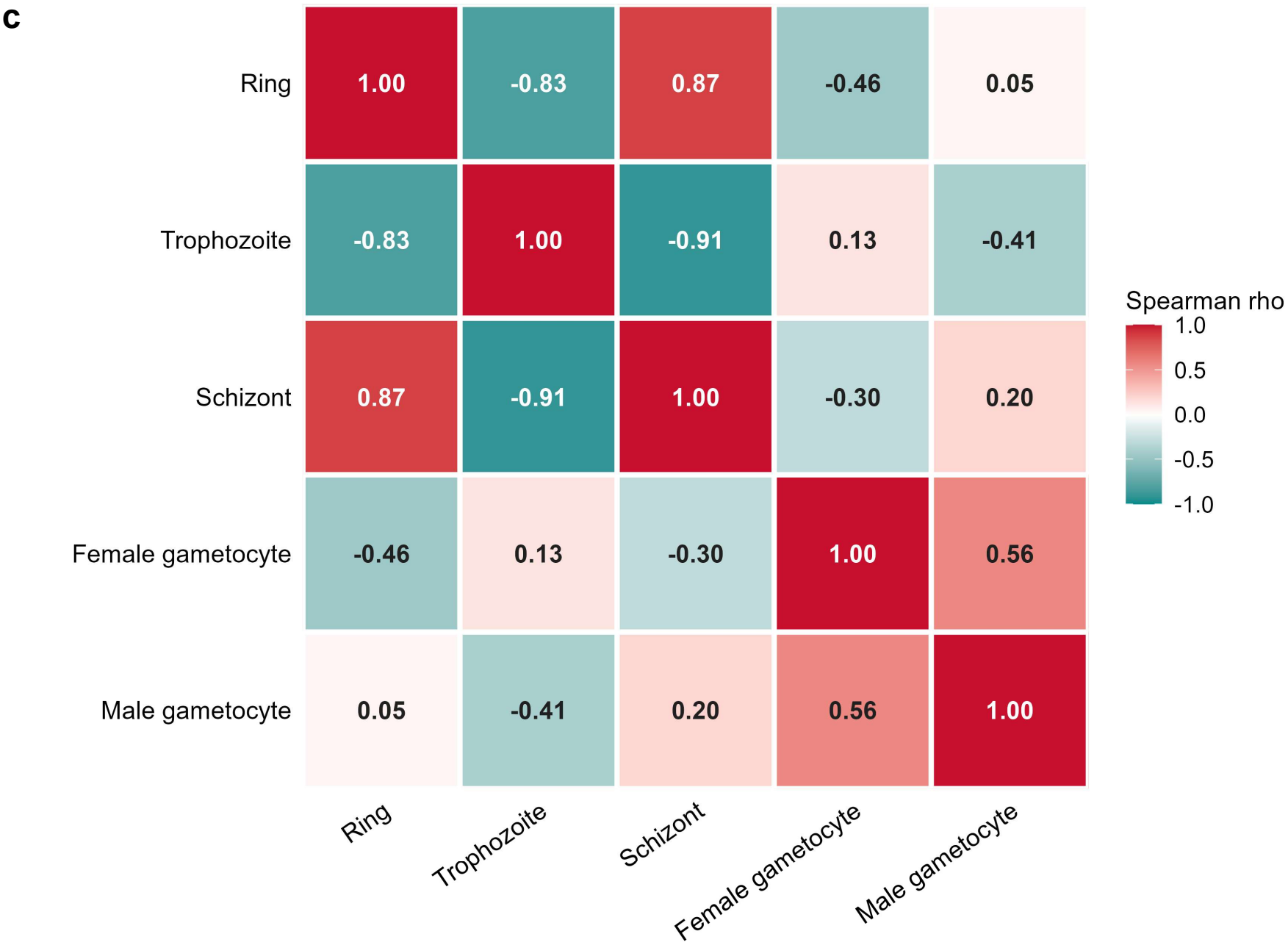
Transcriptomic deconvolution reveals differences in *P. falciparum* developmental-stage composition between SMA and non-SMA. (**a**) Stacked bar plots showing the relative transcriptional contributions of five *P. falciparum* developmental stages inferred using CIBERSORTx in children with non-SMA (n=40) and SMA (n=20). Each bar represents an individual sample, with colors indicating rings, trophozoites, schizonts, female gametocytes, and male gametocytes. Inferred stage contributions sum to one within each sample. (**b**) Box-and-whisker plots comparing inferred developmental-stage contributions between non-SMA and SMA. Between-group differences were evaluated using the Mann-Whitney U test, with *p*-values displayed above each comparison. The horizontal line within each box represents the median, and the box indicates the interquartile range. (**c**) Spearman rank correlation matrix showing pairwise relationships among inferred developmental-stage contributions across all samples (n=60). Each cell displays the Spearman correlation coefficient (ρ), with red indicating positive correlations and teal indicating negative correlations. Color intensity reflects correlation magnitude. Correlations describe relationships among relative, compositional estimates rather than absolute developmental-stage abundances.

### Developmental-Stage Adjustment Reveals Distinct P. falciparum Transcriptional Associations with SMA

To assess how parasite developmental-stage composition influenced SMA-associated transcriptional differences, we compared stage-unadjusted and stage-adjusted gene expression analyses. PCA revealed changes in the distribution of parasite transcriptional profiles following developmental-stage adjustment, with the variance explained by the first principal component (PC1) decreasing from 49.8% to 24.4% (**Figure 4a**).

**Figure 4.**
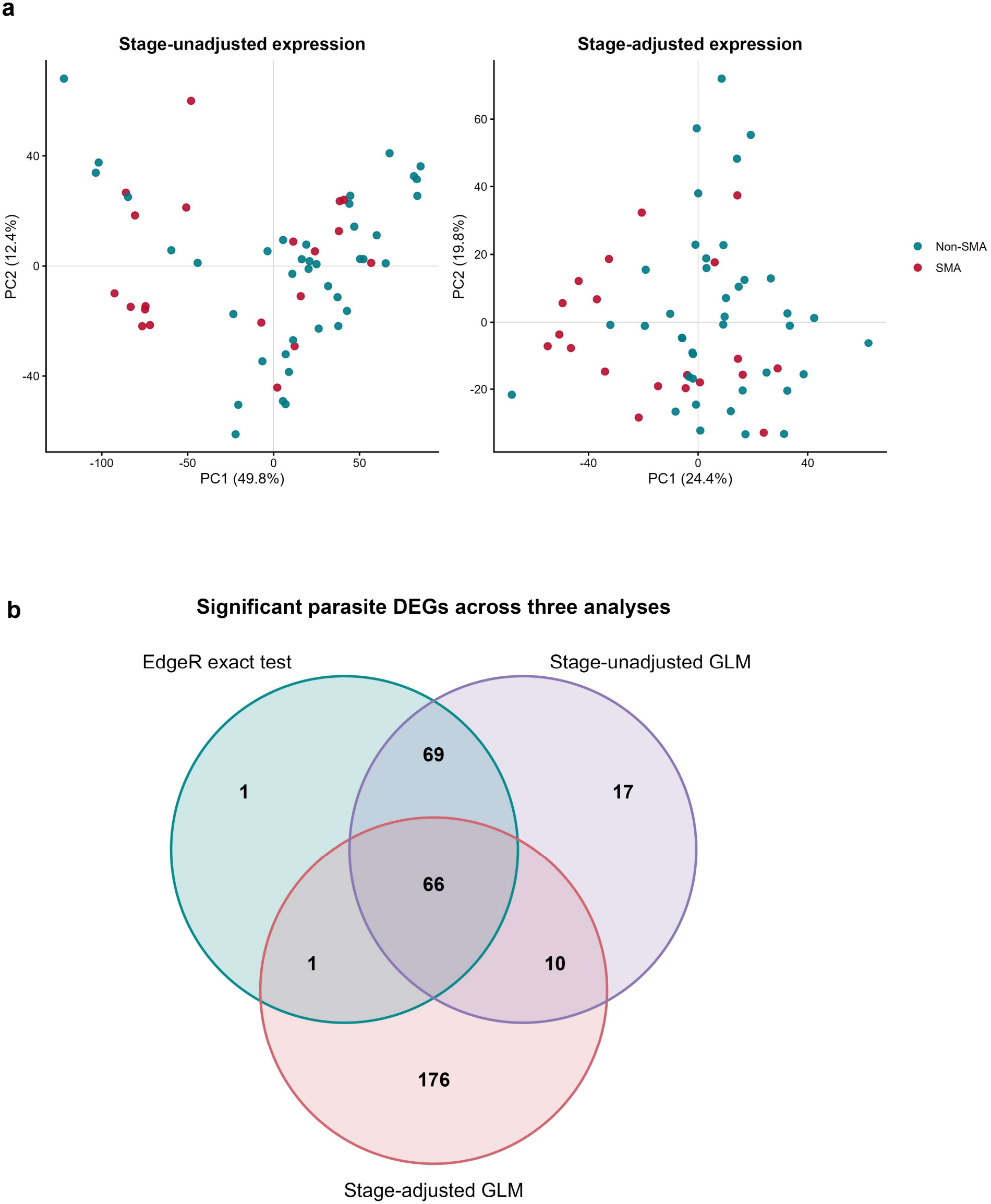
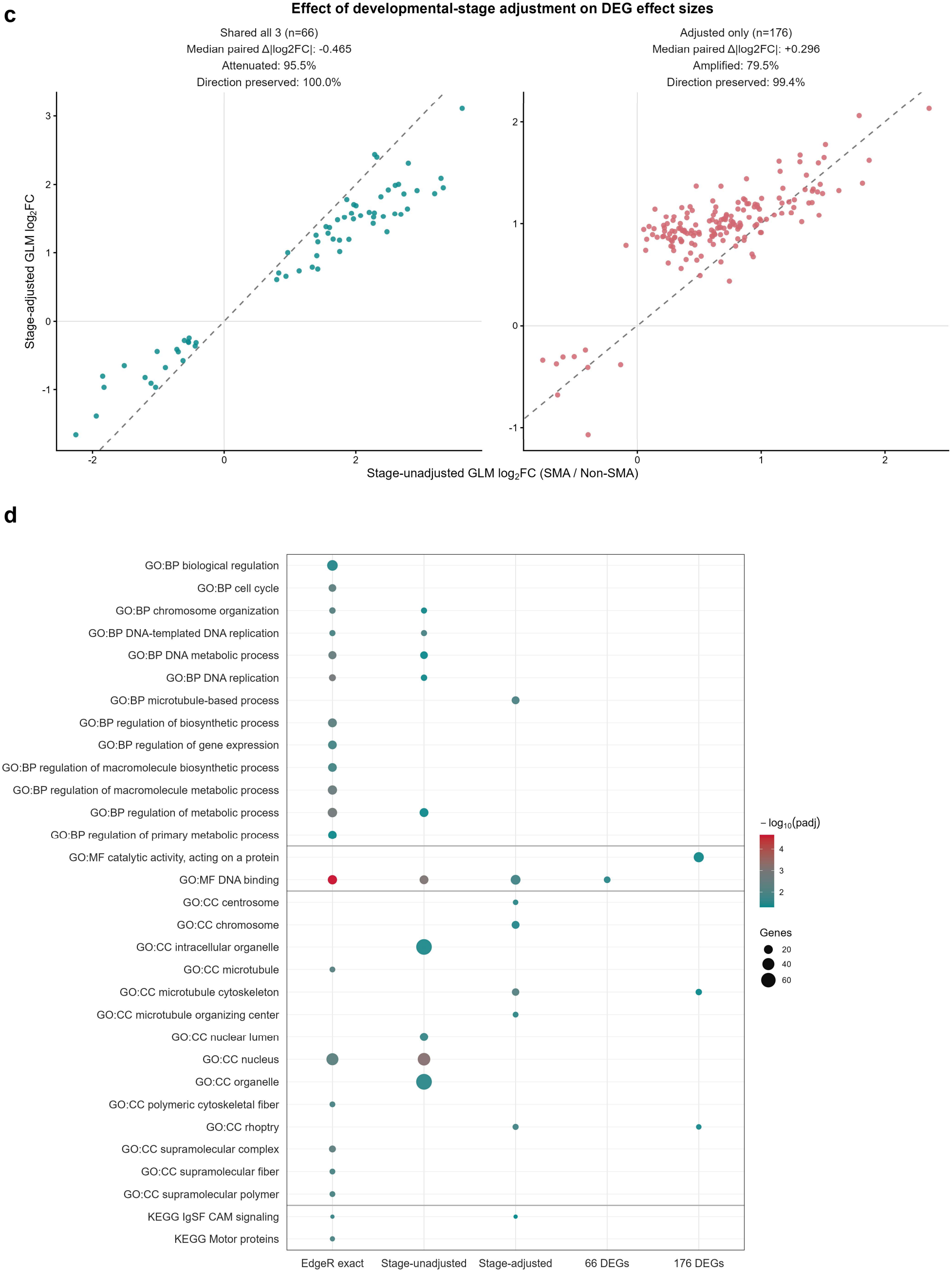
Developmental-stage adjustment reveals distinct *P. falciparum* transcriptional associations with severe malarial anemia (SMA). (**a**) Principal component analysis (PCA) of stage-unadjusted and stage-adjusted parasite gene expression profiles from children with non-SMA (n=40) and SMA (n=20). Transcript abundance was log_2_(TPM+1)-transformed, and developmental-stage effects were removed using gene-wise linear models incorporating CIBERSORTx-derived stage contributions while preserving the clinical-group effect. Percentages on the axes indicate the variance explained by each principal component. (b) Venn diagram showing overlap among DEGs identified using the edgeR exact test (n=137), stage-unadjusted generalized linear model (GLM; n=162), and stage-adjusted GLM (n=253), with significance defined as Benjamini-Hochberg false discovery rate (FDR)<0.05. Sixty-six DEGs were shared across all three approaches, whereas 176 were identified exclusively by the stage-adjusted GLM. (**c**) Comparison of SMA-associated log_2_ fold changes between stage-unadjusted and stage-adjusted GLMs for DEGs shared across all three approaches (n=66) and those identified exclusively following adjustment (n=176). Dashed diagonal lines indicate equal fold changes between models. Median paired changes in absolute log_2_ fold change (Δ|log_2_FC|), percentages exhibiting attenuation or amplification, and percentages retaining the same direction of differential expression are indicated for each group. (**d**) Functional enrichment analysis of DEGs identified by the three analytical approaches and the two DEG subsets (66 shared and 176 stage-adjusted-only genes). Enriched Gene Ontology (GO) terms and pathway annotations were identified using g:Profiler following mapping of PFKE01 identifiers to PF3D7 orthologs. Dot size represents the number of intersecting genes, and color indicates enrichment significance.

Comparison of DEGs across the edgeR exact test, stage-unadjusted GLM, and stage-adjusted GLM identified 137, 162, and 253 DEGs, respectively (**Figure 4b**). Of these, 66 genes were shared across all three analyses, while the stage-adjusted GLM identified 176 DEGs exclusively. An additional 69 genes were shared between the edgeR exact test and stage-unadjusted GLM but were not retained following developmental-stage adjustment.

Developmental-stage adjustment produced distinct changes in the magnitude of SMA-associated expression differences (**Figure 4c**). Among the 66 DEGs shared across all three analyses, absolute log_2_ fold changes were attenuated for 63 genes (95.5%), with a median paired change in absolute log_2_ fold change of -0.465. Despite this attenuation, the direction of differential expression was preserved for all 66 genes (100%). In contrast, among the 176 DEGs identified exclusively by the stage-adjusted GLM, absolute log_2_ fold changes were amplified for 140 genes (79.5%), with a median paired change of +0.296. The direction of differential expression was preserved for 175 of these genes (99.4%).

Functional enrichment analysis revealed differences in the biological processes and cellular components represented among DEGs identified by the three analytical approaches (**Figure 4d; File S2**). The edgeR exact-test DEGs were enriched for DNA replication (*p*=1.14e-03; 11 genes), cell cycle (*p*=4.48e-03; 14 genes), and chromosome organization (*p*=6.43e-03; 9 genes), together with DNA-binding activity (*p*=2.11e-05; 22 genes) and nuclear localization (*p*=5.72e-03; 40 genes). The stage-unadjusted GLM retained enrichment for DNA-templated DNA replication (*p*=1.152e-02; 8 genes) and DNA-binding activity (*p*=8.21e-04; 20 genes), with the nucleus representing the most strongly enriched cellular component (*p*=6.54e-04; 44 genes). In contrast, the stage-adjusted GLM identified enrichment for microtubule-based processes (*p*=1.06e-02; 15 genes), microtubule cytoskeleton (*p*=7.37e-03; 13 genes), and rhoptry components (*p*=1.55e-02; 8 genes). Additional enriched cellular components included the microtubule organizing center (*p*=2.78e-02; 7 genes), centrosome (*p*=2.99e-02; 6 genes), and chromosome (*p*=3.46e-02; 15 genes). Analysis restricted to the 176 DEGs identified solely after developmental-stage adjustment also revealed enrichment for rhoptry (*p*=4.17e-02; 6 genes) and microtubule cytoskeleton (*p*=0.047; 9 genes), together with catalytic activity acting on proteins (*p*=0.044; 27 genes). Among the 66 DEGs shared across all three approaches, DNA-binding activity remained enriched (*p*=0.030; 10 genes; **Figure 4d; File S2**).

### SMA-Associated Variation in P. falciparum Co-expression Modules and Functional Enrichment

To further characterize the relationship between parasite transcriptional networks and SMA, we examined SMA association coefficients (β) across the 12 co-expression modules identified by WGCNA, accounting for parasite developmental-stage composition (**Figure 5a**). Module M1 exhibited the strongest positive association with SMA (β=0.0681, 95% CI: 0.0341-0.1021; *p*=1.84e-04) and was the only module that remained significant following Benjamini-Hochberg correction (FDR=2.21e-03).

**Figure 5.**
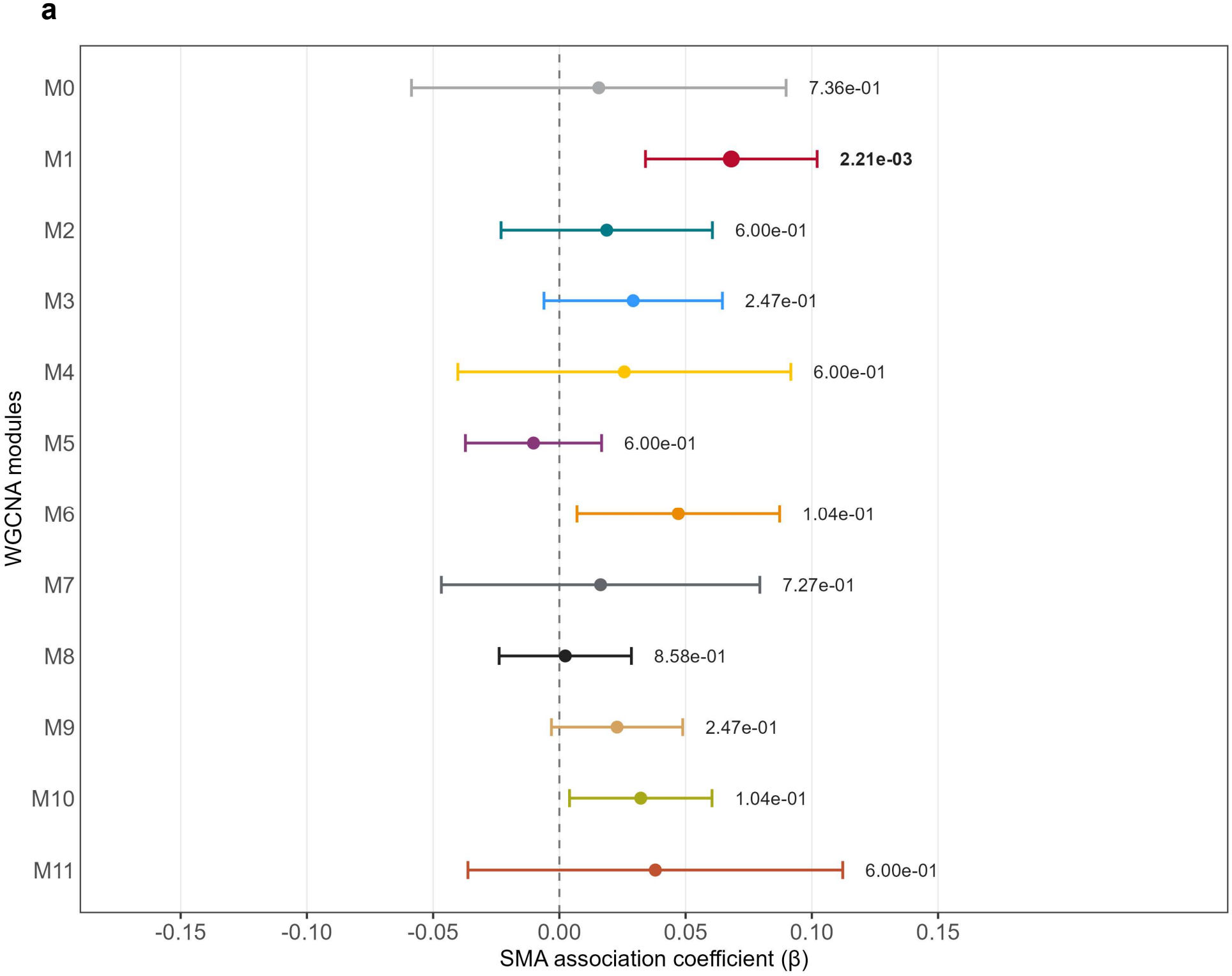
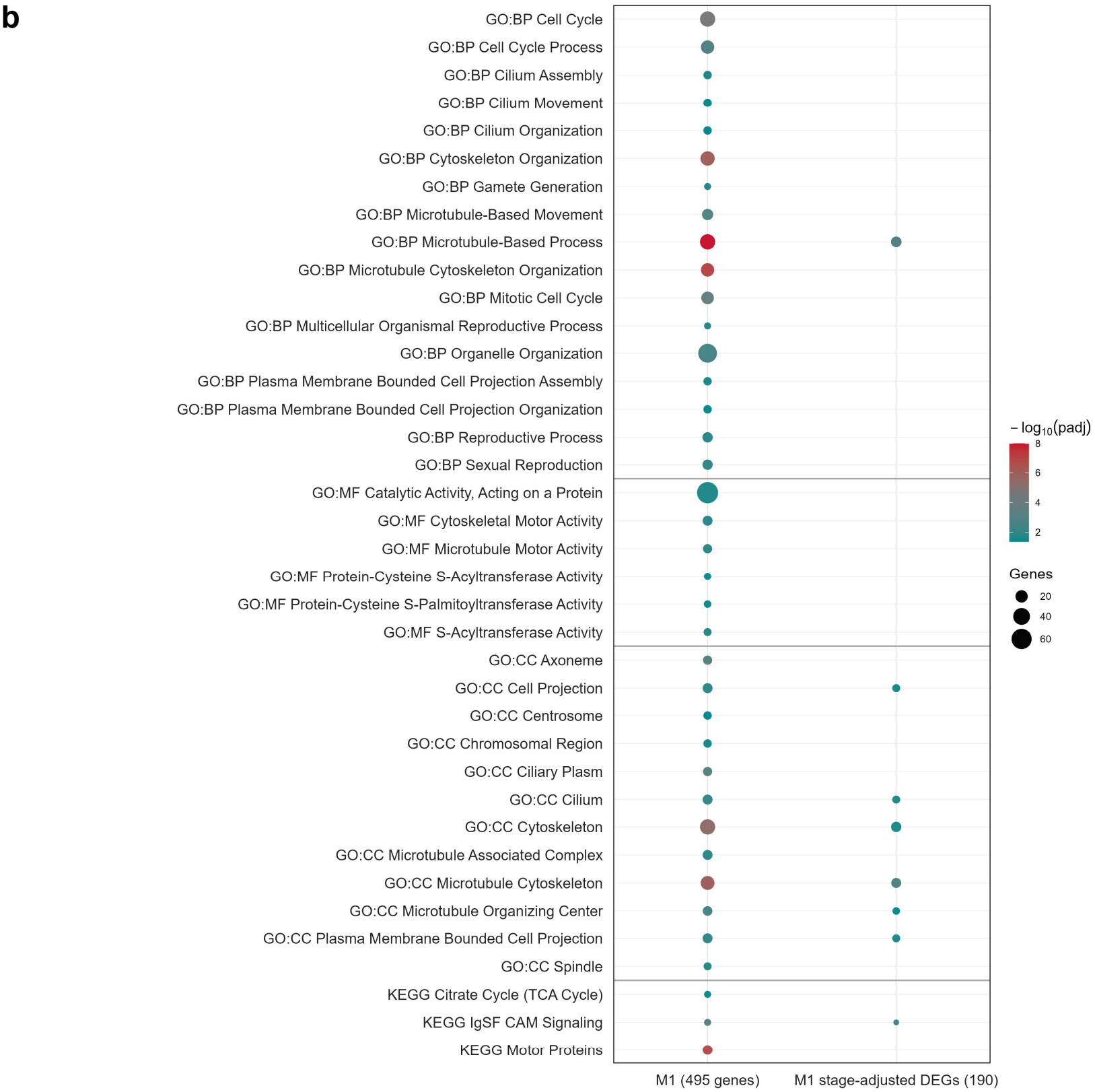
Stage-adjusted associations of *P. falciparum* co-expression modules with severe malarial anemia and functional enrichment of M1. (**a**) Forest plot showing SMA association coefficients (β) and 95% confidence intervals for 12 WGCNA modules following adjustment for parasite developmental-stage composition. M1 was the only module retaining significance after Benjamini-Hochberg correction (FDR=2.21e-03; indicated in bold). (b) Functional enrichment of the complete M1 module (495 genes) and its 190 stage-adjusted differentially expressed genes (DEGs), based on Gene Ontology and KEGG annotations. Dot size represents the number of genes associated with each enriched term, and color indicates enrichment significance [-log₁₀(adjusted *p*-value)].

Given the significant association of M1 with SMA following developmental-stage adjustment and multiple-testing correction, subsequent analyses focused on its functional organization. M1 comprised 495 genes, of which 190 (38.4%) were differentially expressed after stage adjustment (FDR<0.05), with 189 (99.5%) upregulated in SMA. Functional enrichment of the complete M1 module revealed the strongest statistical associations with microtubule-based processes (32 genes; adjusted *p*=9.85e-09), microtubule cytoskeleton organization (24 genes; adjusted *p*=1.19e-07), the KEGG motor proteins pathway (12 genes; adjusted *p*=2.08e-07), and cytoskeleton organization (28 genes; adjusted *p*=1.01e-06). Protein-directed catalytic activity and organelle organization encompassed the largest numbers of genes (66 and 51, respectively), while cell-cycle regulation involved 32 genes. Additional highly enriched annotations included microtubule motor activity, ciliary and axonemal components, chromosomal regions, sexual reproduction, gamete generation, protein S-acylation/palmitoylation, IgSF CAM signaling, and TCA-cycle metabolism (**Figure 5b; File S3**).

Enrichment analysis restricted to the 190 stage-adjusted DEGs identified eight significant annotations, including microtubule-based processes (adjusted *p*=1.27e-03), microtubule cytoskeleton (adjusted *p*=1.79e-03), cytoskeleton (adjusted *p*=0.026), cilium and cell projections (adjusted *p*=0.025 and 0.029), microtubule-organizing centers (adjusted *p*=0.038), and IgSF CAM signaling (adjusted *p*=6.84e-02) (**Figure 5b; File S3**). Although the complete M1 module was enriched for cell-cycle and reproductive-stage processes, these annotations were not significantly enriched among the stage-adjusted DEGs. In contrast, the persistence of microtubule-associated and cytoskeletal enrichment suggests that SMA-associated M1 transcriptional changes extend beyond differences in parasite developmental-stage composition.

To identify highly connected genes contributing to the M1 transcriptional network, we examined intramodular connectivity (kWithin), module membership, and stage-adjusted differential expression (**File S4**). The most highly connected gene was a conserved *Plasmodium* protein of unknown function (PfKE01_040014300; kWithin=125.50, FDR=0.021), which was significantly differentially expressed following developmental-stage adjustment. Among functionally annotated genes, prominent SMA-upregulated members included a putative dynein heavy chain (PfKE01_120007900; kWithin=118.14, FDR=0.046), a sperm tail C-terminal domain-containing protein (PfKE01_140008700; kWithin=112.17, FDR = 0.038), and an axonemal dynein light chain (PfKE01_140008800; kWithin=98.27, FDR=7.83e-04), reinforcing the microtubule-associated and motor-function enrichment of M1. Additional highly connected SMA-upregulated genes included a putative palmitoyltransferase (PfKE01_020018200; kWithin=104.54, FDR=0.017), consistent with protein modification, and plasmepsin IX (PfKE01_140035100; kWithin=110.63, FDR=0.025) and rhoptry neck protein 5 (PfKE01_080023300; kWithin=99.75, FDR=0.040), representing proteolytic and invasion-associated functions. Collectively, these findings linked the stage-adjusted SMA association of M1 to a coordinated transcriptional network encompassing cytoskeletal and motor machinery, protein modification, and parasite invasion-associated functions, while identifying highly connected genes with unresolved biological roles.

### XGBoost-SHAP Modeling Identifies P. falciparum Genes Associated with SMA Classification

XGBoost modeling using parasite gene expression achieved moderate classification between SMA and non-SMA and outperformed clinical covariates alone (**Figure 6a**). Inclusion of clinical covariates (i.e., age, sex, and sickle-cell genotypes) with parasite gene expression features did not improve model performance [median AUC (IQR): covariates only=0.515 (0.313-0.625); genes only=0.719 (0.625-0.813); genes + covariates=0.719 (0.625-0.813)].

**Figure 6.**
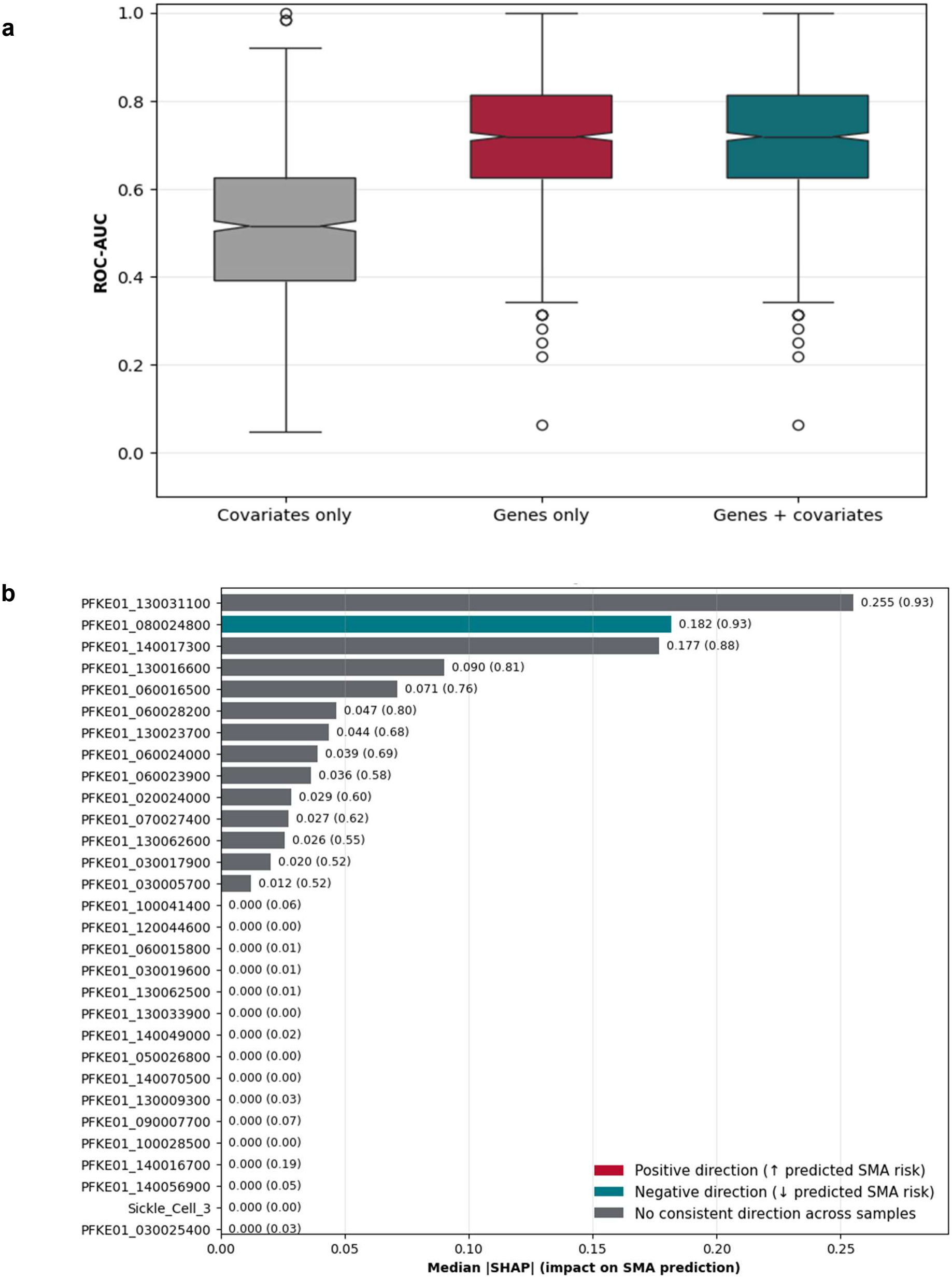
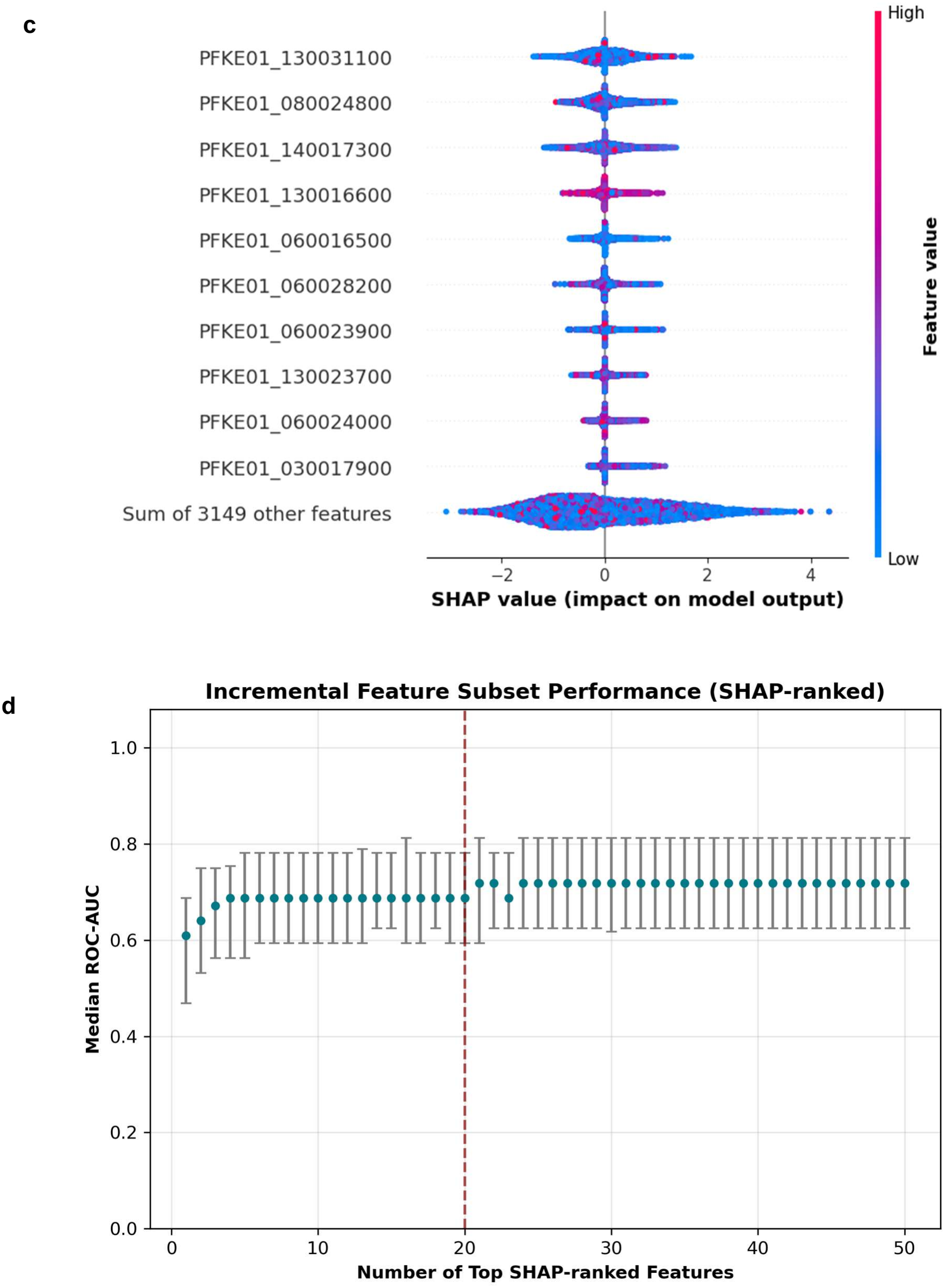
XGBoost and SHAP analyses identify parasite genes associated with SMA classification. (**a**) Cross-validated performance of XGBoost models distinguishing SMA from Non-SMA using parasite gene expression, clinical covariates, or both. Notched boxplots show ROC-AUC distributions from stratified five-fold cross-validation repeated 200 times, with boxes representing the interquartile range (IQR) and central lines indicating medians. (**b**) Directional SHAP feature importance for SMA classification. Features are ranked by median absolute SHAP values across repeated cross-validation analyses. Bar colors indicate the predominant direction of contribution to SMA predictions: turquoise denotes negative contributions, whereas gray indicates no consistent direction. The fraction nonzero represents the proportion of held-out predictions with nonzero SHAP contributions. Sickle_cell_3 denotes HbSS. (**c**) SHAP beeswarm plot showing feature contributions to SMA classification across held-out predictions. Positive and negative SHAP values increase and decrease predicted SMA probability, respectively. Point colors indicate relative feature values (red, higher; blue, lower), and low-impact features are aggregated in the final row. (**d**) Incremental SHAP-guided classification using the top 1–50 parasite genes. Within each training fold, genes were independently ranked by mean absolute SHAP importance, and separate XGBoost models were fitted using the top-*k* genes and evaluated on held-out samples. Points represent median ROC-AUC across repeated cross-validation, with IQR error bars. Performance increased with the number of included genes, reaching a median AUC of approximately 0.719 with 21 genes and remaining broadly stable thereafter.

Cross-validated SHAP analysis identified a small group of parasite genes with consistently high contributions to SMA classification, led by PFKE01_130031100 (conserved *Plasmodium* protein, unknown function) and PFKE01_080024800 (perforin-like protein 5; **Figure 6b**). Of the top-ranked features, PFKE01_080024800 consistently decreased predicted SMA risk, whereas most others showed context-dependent effects across individuals (**Figure 6b and c**).

To investigate the biological relevance of parasite genes contributing to SMA classification, we integrated SHAP feature importance with stage-adjusted differential expression, WGCNA, and functional annotations. Of the 14 genes with nonzero median absolute SHAP importance, eight (57.1%) were differentially expressed after developmental-stage adjustment (FDR<0.05), representing significant enrichment relative to the 253 DEGs among 3,129 tested genes (odds ratio=15.62; Fisher’s exact *p*=3.21e-06). SHAP-prioritized genes were associated with chromatin organization (histones H3, H3 variant, and H2A), mitochondrial function (ISD11 and TIM14), lipid metabolism (acyl-CoA synthetase), protein phosphorylation (protein kinase 5), and nucleic acid metabolism (P1/S1 nuclease), along with perforin-like protein 5 and several proteins of unknown function (**File S5**). Of particular relevance, PFKE01_130031100 (conserved *Plasmodium* protein of unknown function) and PFKE01_060016500 (histone H3) were significantly upregulated in SMA and belonged to M1, the only WGCNA module retaining a significant SMA association after stage adjustment.

Incremental SHAP-based modeling showed that median ROC-AUC increased from 0.61 with the top-ranked gene alone to 0.72 with the top 21 genes, after which performance plateaued (**Figure 6d**). These findings indicate that a relatively small subset of *P. falciparum* genes captures predictive signal associated with SMA, with no incremental improvement from clinical covariates.

To assess the stability of SHAP-based gene prioritization, we quantified how often individual parasite transcripts appeared among the 20 highest-ranked features across 1,000 training folds (**Figure S1**). Six genes were selected in at least 50% of folds, including three selected in more than 75%: PFKE01_130031100 (85.1%), PFKE01_080024800 (81.8%), and PFKE01_140017300 (77.0%). Five of the six consistently selected genes were significant stage-adjusted DEGs, while two, PFKE01_130031100 and PFKE01_060016500 (histone H3), also belonged to the SMA-associated M1 co-expression module (**File S6**). These findings demonstrate concordance between recurrent predictive feature selection, stage-adjusted transcriptional differences, and SMA-associated co-expression structure.

### Cross-Cohort Comparison of Parasite Transcriptional Responses Across Severe-Malaria Phenotypes

To assess the generalizability of parasite transcriptional associations across distinct severe-malaria phenotypes, we compared our Kenyan SMA cohort with the only publicly available independent parasite transcriptomic dataset we identified that was suitable for comparable analyses. The cohort included Gambian children with uncomplicated malaria (UM; n=21) or severe malaria (SM; n=25), characterized by cerebral malaria and/or hyperlactatemia rather than severe anemia (Lee *et al*. 2018). Genome-wide comparison of 2,918 matched parasite genes revealed a significant inverse relationship between disease-associated log_2_ fold changes in the two cohorts (Pearson *r*=-0.322, *p*=2.83e-71; Spearman ρ=-0.344, *p*=4.81e-82), with concordant expression directions for only 38.9% of genes (**Figure 7a**). These findings indicate limited gene-level concordance between parasite transcriptional responses associated with SMA in Kenya and other severe malaria manifestations in The Gambia.

**Figure 7.**
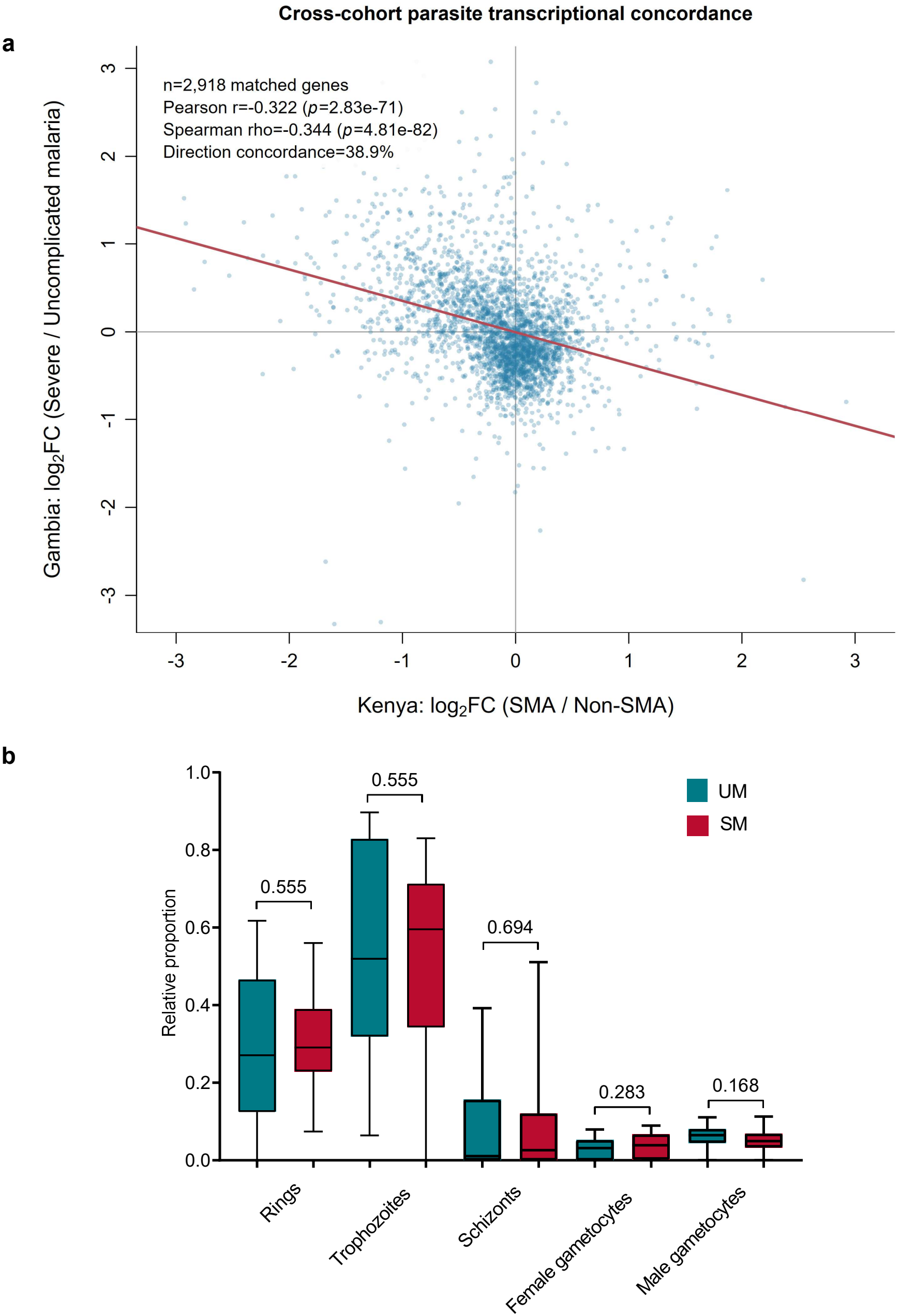
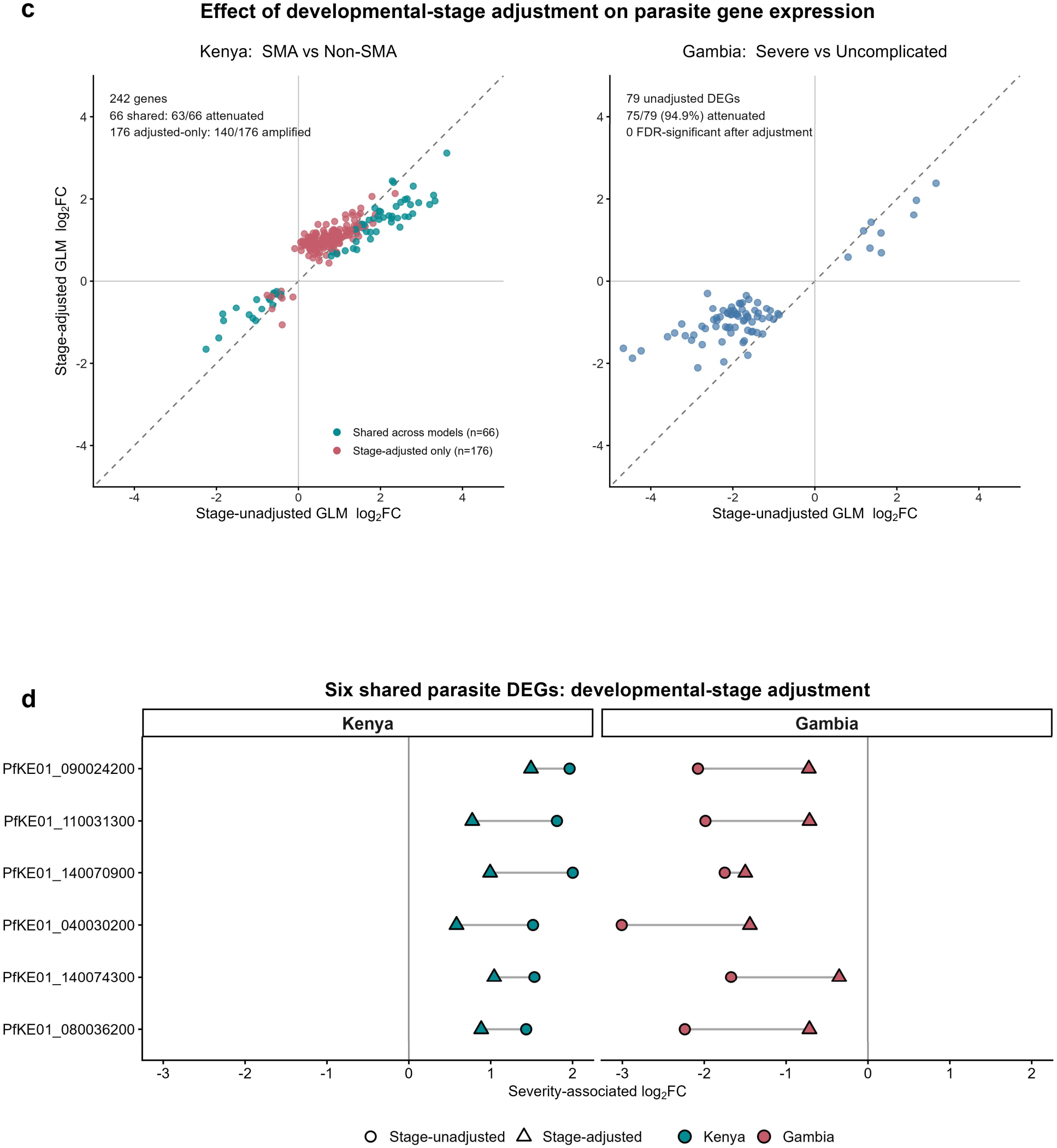
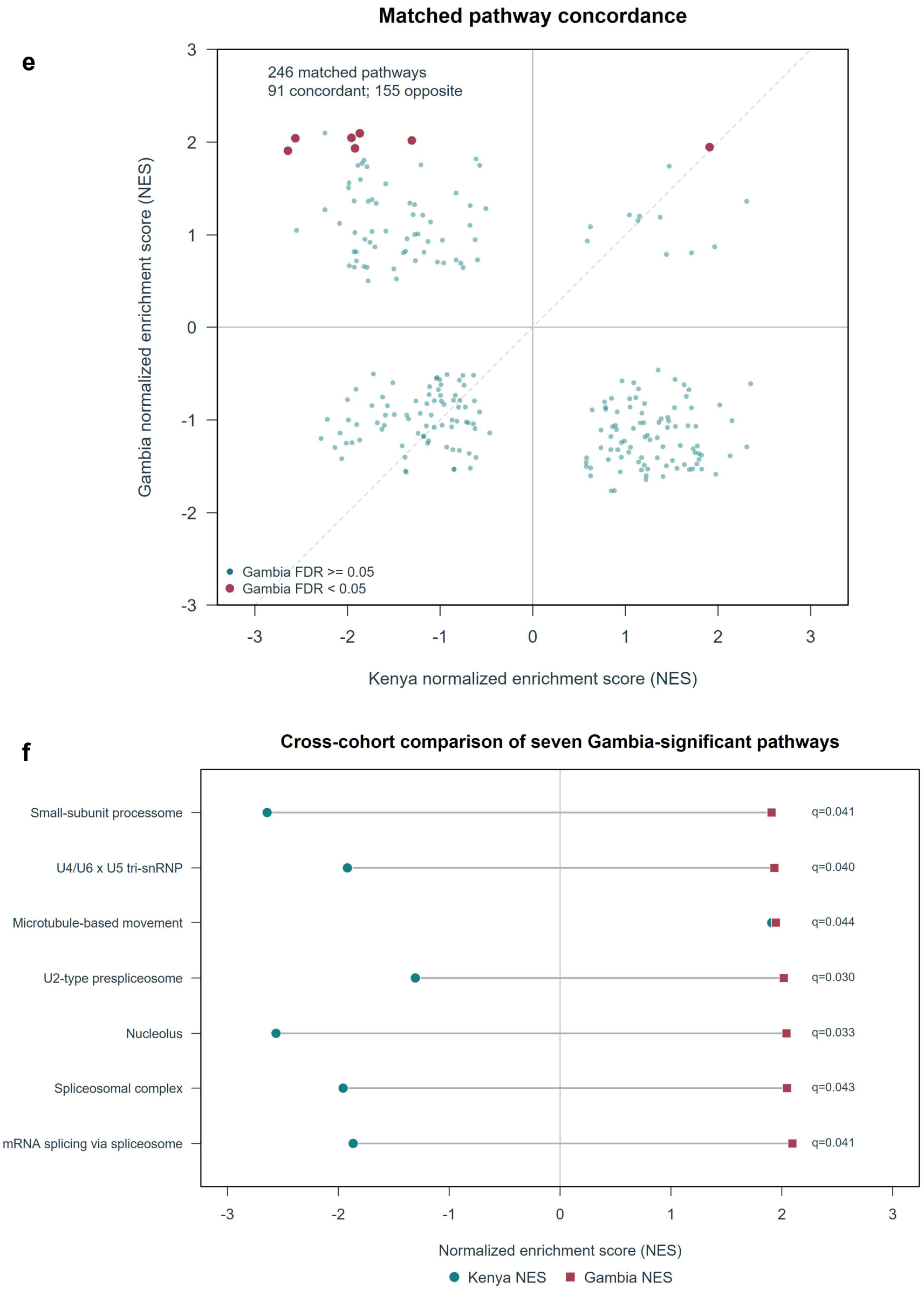
Cross-cohort comparison of *Plasmodium falciparum* transcriptional responses across severe-malaria phenotypes. Parasite transcriptomes were compared between Kenyan children with severe malarial anemia (SMA; n=20) or non-SMA (n=40) and Gambian children with severe malaria (SM; n=25) or uncomplicated malaria (UM; n=21). **(a)** Comparison of log₂ fold changes for 2,918 matched parasite genes between Kenyan SMA versus non-SMA and Gambian SM versus UM. Pearson (*r*=-0.322, *p*=2.83e-71) and Spearman (ρ=-0.344, *p*=4.81e-82) correlations indicate inverse transcriptional associations, with 38.9% directional concordance. **(b)** CIBERSORTx-inferred developmental-stage proportions in Gambian UM and SM samples, including rings, trophozoites, schizonts, and female and male gametocytes. Between-group comparisons used two-sided Mann–Whitney U tests, with nominal *p*-values shown. **(c)** Comparison of stage-unadjusted and stage-adjusted log₂ fold changes in both cohorts, illustrating changes in effect magnitude and differential-expression significance following adjustment for parasite developmental-stage composition. **(d)** Stage-unadjusted and stage-adjusted log₂ fold changes for six shared differentially expressed parasite genes, highlighting cross-cohort differences in expression direction and sensitivity to developmental-stage adjustment. **(e)** Comparison of normalized enrichment scores (NES) for 246 matched Gene Ontology (GO) and KEGG gene sets. Enrichment directions were concordant for 91 gene sets (37.0%) and opposing for 155 (63.0%). Gene sets significant in Gambia (FDR *q*<0.05) are distinguished. **(f)** Comparison of NES values for seven Gambian FDR-significant gene sets. Six were also significant in Kenya, five with opposing enrichment directions. Microtubule-based movement was positively enriched in both cohorts. Gambian FDR *q*-values are indicated. Gene-set enrichment analyses in panels (**e-f**) used stage-unadjusted edgeR signed-Z rankings. Positive NES values indicate enrichment toward severe disease, and negative values indicate enrichment toward the respective comparison group. Complete enrichment statistics are provided in Table S8.

To investigate the influence of parasite developmental-stage composition, we compared inferred stage proportions between clinical groups in the Gambian cohort. Unlike in the Kenyan SMA cohort, no significant differences were observed in the proportions of rings, trophozoites, schizonts, or male and female gametocytes (all *p*>0.05; **Figure 7b**). However, developmental-stage adjustment substantially altered estimated disease-associated expression differences in both cohorts (**Figure 7c**). In the Gambian dataset, 79 genes were differentially expressed before developmental-stage adjustment, with 75 (94.9%) exhibiting attenuated absolute log_2_ fold changes following adjustment; none remained significant at FDR<0.05. In the Kenyan cohort, stage adjustment identified additional SMA-associated transcripts, including 176 DEGs detected exclusively by the adjusted model.

Examination of six shared parasite DEGs further showed opposing disease-associated expression directions between cohorts, with effect-size changes after developmental-stage adjustment (**Figure 7d**). Collectively, these findings indicate that parasite transcriptional responses differ substantially across severe-malaria phenotypes and are sensitive to developmental-stage composition. The Gambian cohort therefore provides an independent cross-phenotype comparison rather than direct replication of the SMA-associated transcriptional signature.

To assess functional concordance across cohorts, we compared gene-set enrichment profiles using stage-unadjusted differential-expression rankings. Among 246 matched GO and KEGG gene sets, 91 (37.0%) showed concordant enrichment directions, whereas 155 (63.0%) showed opposite enrichment directions (**Figure 7e**). Seven pathways were significantly enriched in the Gambian cohort (FDR<0.05), six of which were also significant in Kenya. Five demonstrated opposing enrichment directions, predominantly involving RNA processing, spliceosomal organization, and nucleolar functions (**Figure 7f** and **File S7**). In contrast, microtubule-based movement was positively enriched in both cohorts (Kenya NES=1.91, FDR=0.0186; Gambia NES=1.95, FDR=0.0436). These findings indicate that parasite transcriptional associations with severe malaria involve overlapping biological processes but predominantly divergent enrichment patterns across clinical phenotypes.

## DISCUSSION

SMA remains one of the most life-threatening manifestations of pediatric *P. falciparum* malaria in holoendemic regions (Okoyo *et al*. 2021; Perkins *et al*. 2011). Although host mechanisms contributing to SMA during blood-stage *P. falciparum* infection, including parasite-induced hemolysis, immune-mediated RBC destruction, suppressed erythropoiesis, and dyserythropoiesis (Cowman *et al*. 2012; Perkins *et al*. 2011), have been investigated, the functional organization of parasite transcriptional responses associated with SMA remains poorly understood. Our previous analysis of the host peripheral blood transcriptome in this same pediatric cohort identified extensive immune, inflammatory, erythropoietic, and metabolic dysregulation associated with SMA (Anyona *et al*. 2024). The complementary parasite transcriptomic analyses presented here identify differences in inferred developmental-stage composition, disease-associated gene expression, and co-expression structure. Importantly, accounting for developmental-stage composition substantially changed the detectable transcriptional associations with SMA and revealed a microtubule-associated module that remained significant after multiple-testing correction. These observations provide a framework for examining parasite transcription in the altered host environment associated with pediatric SMA.

Children with SMA exhibited the expected hematological features of severe anemia, including lower hematocrit and RBC counts and elevated RDW and MCV, consistent with altered erythropoiesis (Anyona *et al*. 2012). Elevated white blood cell and lymphocyte counts were also observed in SMA, consistent with heightened immune activation during severe disease (Raballah *et al*. 2017). These hematological and immunological differences occurred despite comparable peripheral parasite densities, providing important biological context for the distinct parasite transcriptional programs associated with SMA.

The initial stage-unadjusted gene-set enrichment analysis revealed distinct and coordinated *P. falciparum* transcriptional programs associated with SMA. Among 78 significantly enriched gene sets, 25 were enriched toward SMA and 53 toward non-SMA, forming functional clusters involving cell division, nucleic acid metabolism, and protein synthesis. SMA-associated enrichment included mitotic cell-cycle regulation, DNA replication and repair, microtubule organization, kinetochore functions, and chromatin-associated processes, with mitotic cell-cycle regulation exhibiting the strongest positive enrichment (NES=2.35). These findings highlight a coordinated transcriptional signature involving parasite nuclear division, chromosome organization, and proliferative processes, consistent with the developmental transcriptional cascade and specialized mitotic machinery of *P. falciparum* (Bozdech *et al*. 2003; Gerald *et al*. 2011; Le Roch *et al*. 2003). Conversely, non-SMA-associated enrichment included ribosome biogenesis, translation initiation, RNA processing and splicing, and RNA polymerase-associated functions. Small-subunit processome showed the strongest negative enrichment (NES=-2.64). These findings highlight the importance of transcriptional and post-transcriptional regulation during the intraerythrocytic development of P. falciparum(Bozdech *et al*. 2003; Otto *et al*. 2010). Collectively, these opposing patterns reveal distinct parasite transcriptional programs associated with SMA and non-SMA and provide a functional framework that we subsequently explored through developmental-stage deconvolution and stage-adjusted analyses. This allowed us to identify disease-associated signatures beyond variation in parasite developmental-stage composition.

The stage-unadjusted WGCNA identified five co-expression modules positively associated with SMA following multiple-testing correction. The hub genes of M9 and M10, *Pf*ClpY and *Pf*HSP70-3, are implicated in protein quality control, proteostasis, and cellular stress responses (Akide-Ndunge *et al*. 2009; Rathore *et al*. 2011), whereas the hub genes of M1, M3, and M6 encode conserved *Plasmodium* proteins of unknown function. The central positioning of the characterized hub genes within their respective co-expression networks highlights protein homeostasis and stress adaptation as potential components of the parasite transcriptional response associated with SMA. These initial network-level observations complement the functional signatures identified through GSEA and provide a foundation for subsequent stage-adjusted network analyses to further resolve the molecular architecture associated with SMA.

Deconvolution of bulk parasite RNA-seq profiles revealed distinct developmental-stage compositions associated with SMA, characterized by a higher relative proportion of trophozoites and female gametocytes and reduced representation of ring-stage parasites. Schizonts showed a trend toward reduced representation in SMA, whereas male-gametocyte proportions were comparable between clinical groups. These findings highlight differences in asexual and sexual developmental programs associated with SMA and provide biological context for the transcriptional signatures identified through GSEA and WGCNA. The distribution of parasite developmental stages in peripheral blood is influenced by maturation, sequestration of infected erythrocytes, and stage-specific tissue localization (Chawla *et al*. 2021; Meibalan and Marti 2017). Previous investigations have linked parasite transcriptional profiles to infected-erythrocyte circulation time (Thomson-Luque *et al*. 2021). Although deconvolution estimates reflect relative stage-associated transcriptional signatures rather than absolute parasite abundance, the observed differences provide a biological rationale for incorporating developmental-stage composition into subsequent differential expression and co-expression network analyses to further resolve the molecular signatures associated with SMA.

Incorporating parasite developmental-stage composition into the differential expression analysis substantially expanded and refined the transcriptional landscape associated with SMA. The edgeR exact test and stage-unadjusted generalized linear model identified 137 and 162 DEGs, respectively, compared with 253 in the stage-adjusted model. Among the 66 DEGs shared across all three analyses, the direction of differential expression was preserved, although absolute effect sizes were attenuated for 63 genes (95.5%) following stage adjustment. Conversely, 176 DEGs emerged exclusively after adjustment, with increased absolute effect sizes observed for 140 (79.5%) of these genes. These complementary patterns demonstrate how developmental-stage heterogeneity can both amplify and conceal transcriptional associations with SMA. Importantly, the stage-adjusted analysis extended the molecular characterization of SMA beyond what conventional differential expression approaches provide. This approach uncovered previously unrecognized disease-associated transcriptional signatures and offered a more refined framework for investigating the underlying parasite biology.

Developmental-stage adjustment further delineated the functional characterization of the SMA-associated transcriptome. Both stage-unadjusted differential expression approaches highlighted DNA replication, DNA-binding activity, and nuclear-associated functions, consistent with the cell-cycle signatures identified through GSEA. In contrast, the stage-adjusted DEGs revealed prominent enrichment of microtubule-based processes, cytoskeletal organization, microtubule-organizing centers, centrosomes, and rhoptry-associated components. Enrichment of the rhoptry and microtubule cytoskeleton was also observed among the 176 DEGs identified uniquely after stage adjustment. DNA-binding activity remained enriched among the 66 DEGs shared across all three analytical approaches. Given the central roles of microtubule organization in parasite division and rhoptry-associated proteins in erythrocyte invasion (Cowman *et al*. 2017; Gerald *et al*. 2011), these findings highlight parasite structural organization, intracellular dynamics, and invasion-associated machinery as prominent biological features of the SMA-associated transcriptome. Collectively, these observations provide a functional foundation for investigating how these processes are organized within parasite co-expression networks.

Following developmental-stage adjustment, M1 emerged as the only co-expression module significantly associated with SMA (FDR=2.21e-03). Of the 495 genes comprising M1, 190 (38.4%) were differentially expressed after stage adjustment, with 189 (99.5%) exhibiting higher expression in SMA. Functional enrichment of the complete module revealed a coordinated transcriptional network encompassing microtubule-based processes, cytoskeletal organization, motor protein activity, cell-cycle regulation, and reproductive processes. Microtubule-associated and cytoskeletal functions remained central when enrichment was restricted to the 190 stage-adjusted DEGs, whereas cell-cycle and reproductive annotations were no longer significantly enriched. The convergence of differential expression and network-based analyses highlights microtubule-associated machinery and cytoskeletal organization as key features of the parasite transcriptome in children with SMA.

The functional architecture of M1 was further illustrated by its highly connected genes, including putative dynein heavy- and light-chain proteins and a sperm-tail C-terminal domain-containing protein. These findings are particularly relevant given the localization of microtubule-associated motor proteins during *P. falciparum* merozoite development and the evidence implicating dynein in erythrocyte invasion (Fowler *et al*. 2001). Additional highly connected genes included a putative palmitoyltransferase, indicating protein modification pathways implicated in parasite development and pathogenesis (Jones *et al*. 2012), along with plasmepsin IX and rhoptry neck protein 5, which represent invasion-associated machinery. Importantly, plasmepsin IX is essential for rhoptry biogenesis and erythrocyte invasion (Nasamu *et al*. 2017). The most highly connected gene in M1 encoded a conserved *Plasmodium* protein of unknown function (PfKE01_040014300), making it a compelling candidate for functional characterization. Collectively, these findings reinforce the functional signatures identified following developmental-stage adjustment and identify a coordinated molecular network linking parasite cytoskeletal organization, motor machinery, protein modification, and invasion-associated functions to SMA.

Beyond the prominent cytoskeletal and invasion-associated signatures, proteostasis, RNA processing, and metabolic adaptation are additional biological processes of interest in SMA. Previous investigations have highlighted the importance of mitochondrial protein quality control and cellular stress responses (Akide-Ndunge *et al*. 2009; Rathore *et al*. 2011), protein translation and spliceosomal function (Hossain *et al*. 2013; Jackson *et al*. 2011), and acquisition of host-derived nutrients (Counihan *et al*. 2021) in the growth and survival of *P. falciparum*. Identifying protein homeostasis-associated hub genes in the stage-unadjusted co-expression networks, along with differential enrichment of RNA-processing pathways, highlights additional regulatory processes associated with SMA. These observations support integrating transcriptomic, proteomic, and metabolic profiling to further characterize parasite adaptation within the severely anemic host environment.

Machine-learning analyses provided a complementary framework for evaluating the classification potential of parasite transcriptional profiles and prioritizing genes associated with SMA. XGBoost models incorporating parasite gene expression achieved substantially greater classification between SMA and non-SMA than models based on clinical covariates alone (median ROC-AUC=0.719 versus 0.515), with no further improvement after integrating clinical variables. SHAP analysis identified a conserved *Plasmodium* protein of unknown function (PFKE01_130031100) and perforin-like protein 5 (PFKE01_080024800) as the leading classification features. Interestingly, perforin-like protein 5 consistently decreased predicted SMA probability, whereas most other prioritized genes exhibited context-dependent effects across individuals. These findings highlight the heterogeneity of transcriptional profiles associated with SMA. Incremental SHAP-guided modeling further demonstrated that ∼20-21 parasite genes captured most of the transcriptional information distinguishing SMA from non-SMA.

Integration of SHAP-based gene prioritization with stage-adjusted differential expression and co-expression network analyses revealed substantial convergence across analytical approaches. Eight of the 14 genes with nonzero median absolute SHAP importance were stage-adjusted DEGs, representing significant enrichment (OR=15.62, *p*=3.21e-06). These prioritized genes encompassed functions involving chromatin organization, mitochondrial function, lipid metabolism, protein phosphorylation, and nucleic acid metabolism, as well as several conserved proteins of unknown function. Moreover, six genes were consistently prioritized across at least 50% of the 1,000 training folds, with three selected in more than 75%. Five of these six genes were stage-adjusted DEGs, including the conserved protein of unknown function (PFKE01_130031100) and histone H3 (PFKE01_060016500), both of which belonged to the SMA-associated M1 module. Taken together, the convergence of predictive feature importance, selection stability, differential expression, and co-expression network membership provides a framework for prioritizing a focused group of parasite genes for functional characterization and independent validation.

Previous studies in Malian children further illustrate the heterogeneity of parasite transcriptional profiles. Cummings *et al*. identified relatively few SMA-associated DEGs, with the number varying according to the clinical history of the uncomplicated malaria comparison group (Cummings *et al*. 2025). Bradwell *et al*. demonstrated transcriptional differences across successive malaria infections (Bradwell *et al*. 2020), suggesting that prior malaria exposure may also influence parasite gene expression. Considered alongside our findings, these observations underscore the importance of clinical phenotype, infection history, and developmental-stage composition in resolving disease-associated parasite transcriptional networks.

Comparison with the independent Gambian parasite transcriptomes reported by Lee *et al*. provided an opportunity to investigate how many parasite transcriptional signatures are shared across distinct severe-malaria phenotypes (Lee *et al*. 2018). Across 2,918 matched parasite genes, disease-associated expression differences were inversely correlated (Pearson r=-0.322), with directional concordance observed for only 38.9% of genes. Although inferred developmental-stage proportions did not differ significantly between Gambian children with severe and uncomplicated malaria, adjusting for developmental stage substantially altered the transcriptional associations in both cohorts. In the Gambian cohort, developmental-stage adjustment attenuated the magnitude of differential expression for 75 of the 79 stage-unadjusted DEGs (94.9%); none remained significant after multiple-testing correction. Conversely, developmental-stage adjustment in the Kenyan cohort revealed 176 additional SMA-associated DEGs. Opposing expression patterns among six shared DEGs further illustrated divergent transcriptional signatures between cohorts. These findings illustrate the importance of incorporating parasite developmental-stage composition into transcriptomic investigations of severe malaria. The results further suggest that distinct clinical manifestations may be associated with different parasite transcriptional programs, potentially influenced by host and epidemiological characteristics.

Functional comparison of the stage-unadjusted transcriptional profiles revealed both shared and divergent biological processes across cohorts. Among 246 matched GO and KEGG gene sets, 155 (63.0%) exhibited opposing enrichment directions. Six of the seven significantly enriched gene sets in the Gambian cohort were also significant in Kenya, with five exhibiting opposing enrichment directions, predominantly involving RNA processing, spliceosomal organization, and nucleolar functions. In contrast, microtubule-based movement was positively enriched toward severe disease in both cohorts, with highly similar enrichment magnitudes (Kenya NES=1.91; Gambia NES=1.95). This shared functional signature is particularly significant given the importance of microtubule-associated processes and cytoskeletal organization in the stage-adjusted differential expression and co-expression network analyses of the Kenyan cohort. Collectively, these comprehensive analytical findings identify microtubule-associated machinery as a candidate biological feature shared across severe malaria manifestations, within divergent transcriptional programs that warrant further investigation in clinically defined malaria phenotypes.

In summary, our findings define a distinct *P. falciparum* transcriptional landscape associated with pediatric SMA and establish the importance of developmental-stage composition in resolving disease-associated molecular signatures. Integrating differential expression, co-expression network analysis, and machine learning identifies microtubule-associated machinery, cytoskeletal organization, and invasion-associated processes as key features of the SMA-associated parasite transcriptome, and prioritizes a focused set of genes for functional characterization. Independent cross-cohort comparisons between the Kenyan and Gambian cohorts also identify shared microtubule-associated signatures alongside divergent transcriptional programs across severe-malaria phenotypes. Together, these findings advance our understanding of *P. falciparum* biology in pediatric SMA and establish a molecular framework for elucidating the mechanisms underlying severe malaria pathogenesis.

## Data Availability

The raw and processed RNA-seq data generated in this study are publicly available through the NCBI Gene Expression Omnibus (GEO) under accession number GSE316842. The publicly available raw sequencing data used for the independent severe-malaria analysis are available under accession number E-MTAB-6413 (Lee *et al*. 2018).

## ACKNOWLEDGEMENTS

The authors thank the University of New Mexico-Kenya team for their contributions to the study: Nicholas O. Ondiek, Anne A. Ong’ondo, Everlyne A. Modi, Joan L. A. Ochieng, Duncan O. Njega, Joseph Oduor, Moses Ebungure, Moses Lokorkeju, Rodney B. Mongare, and Vincent Omanje. We thank the children who participated in the study and their parents and guardians.

## Contributor Information

### Contributions

COO: Conducted experiments, data analysis, and manuscript writing. SWO: Data analysis and manuscript review and editing. SAW: Data analysis and manuscript review and editing. IH: Project supervision, technical support, manuscript review and editing. PDS: Manuscript review and editing. CO: Project supervision, manuscript review and editing. SBA: Project supervision, conducted experiments, manuscript review and editing. KAS: Data analysis and manuscript review and editing. BHM: Data analysis and manuscript review and editing. QC: Project supervision, technical support, data analysis, and manuscript review and editing. DJP: Designed the study, project supervision, data analysis, and co-wrote the manuscript.

